# Advancing neuroprosthetic speech decoding from electrocorticographic recordings

**DOI:** 10.64898/2026.11.30.770354

**Authors:** Ekaterina Morozova, Zhuoxuan Li, Ankit Kumar, David Moses, Edward Chang

**Affiliations:** Kaon Corporation, San Francisco, CA; University of California, San Francisco, CA

**Author notes:** Equal contribution (Ekaterina Morozova, Zhuoxuan Li).

## Abstract

Speech neuroprostheses have the potential to restore naturalistic communication for individuals living with severe disabilities by decoding brain activity into speech or text. Despite the use of electrocorticographic (ECoG) recordings for initial proof-of-concept demonstrations, the upper bound on speech-neuroprosthetic performance attainable with ECoG signals has remained relatively underexplored. Here, we describe an improved framework for decoding text from ECoG signals at significantly higher performance levels than prior approaches, using previously recorded data from a clinical-trial participant with severe limb and vocal paralysis due to brainstem stroke. We show that performance improvements are attributed to three key modifications to the decoding framework: 1) extending beyond canonical high-gamma range (70–150 Hz) during feature preprocessing to include spectral content up to 300 Hz, 2) using conformer layers to jointly capture local and long-range temporal patterns in the data, and 3) fine-tuning a large language model (LLM) to determine the most likely sentence given the decoded greedy phoneme sequence and decoded sentence candidates from an ensemble of conformer-based decoders. In offline analyses with the new framework, we achieve a median word error rate of 5.0% (a five-fold reduction in error relative to the prior study), with an average decoding rate of 82 words per minute and a vocabulary of over 1000 words. Notably, these improvements were entirely algorithmic and did not arise from the inclusion of any new data. Overall, this work demonstrates that improved feature engineering and modern machine learning approaches can unlock additional information present in ECoG signals, suggesting that the upper bound of speech decoding from ECoG has not yet been observed and further illustrating the clinical viability of ECoG for high-performance speech-neuroprosthetic applications.

## Introduction

Losing the ability to speak is a devastating consequence of certain neurological disorders such as stroke and amyotrophic lateral sclerosis, leading to impaired communication, difficulty performing daily activities, and social isolation^1,2^. Assistive-communication technology can help restore some lost communicative capabilities to patients who are physically unable to speak, but existing commercially available devices cannot facilitate communication at rates approaching natural speech^3^. Speech neuroprostheses, a type of brain-computer interface (BCI), are emerging as a promising new type of assistive technology, enabling the decoding of language from the brain activity of a user as they attempt to speak or imagine speaking^4^.

Since the first speech neuroprosthesis was demonstrated using electrocorticographic (ECoG) recordings^5^, many groups have further optimized speech-decoding performance by exploring different algorithms and recording modalities^6^. A follow-up study to the original demonstration showed that an ECoG array with higher density and the use of modern machine learning algorithms could enable a person with vocal paralysis to communicate with a broader vocabulary through text, audible speech, and the animation of a facial avatar^7^. In parallel, approaches employing intracortical neural interfaces have also shown substantial promise for speech-neuroprosthetic applications^8–11^, enabling a user to achieve long-term independent use of a BCI for communication^12,13^. Recent studies with ECoG arrays have focused on optimizations including broadening use cases and reducing decoding latency^14–16^, although there have been fewer recent speech-neuroprosthetic studies with this recording modality compared to intracortical recordings. Generally, the upper bound on performance attainable with ECoG signals has remained relatively underexplored.

Here, we demonstrate a modernized framework for decoding text from ECoG recordings, using an existing offline dataset of high-resolution ECoG signals from an ongoing clinical trial (ClinicalTrials.gov; NCT03698149)^7^. In this prior study, the brain activity of a person with anarthria due to brainstem stroke was decoded into text in real time as she silently attempted to say full sentences. In the present work, we made several key improvements to the original decoding pipeline, most notably in feature engineering and in the model architectures used for neural decoding and language modeling. We show that each individual modification led to improved decoder performance, and when combined, led to a median word error rate of 5.0% on held-out test data, compared to 25% in the prior study.

Together, our findings provide empirical insights into the benefits of feature engineering and modern machine learning architectures to improve speech-neuroprosthetic performance with ECoG-based BCIs, informing future studies that can further assess the efficacy of these approaches during real-time use. Furthermore, our results suggest that the upper bound on speech decoding from ECoG data has not yet been reached and provide additional evidence supporting the clinical viability of ECoG-based speech neuroprostheses.

## Results

### Optimizations to feature extraction and model architecture improve text-decoding performance

Since the first demonstration of high-performance speech decoding from electrocorticography (ECoG)^7^, the performance of speech recognition from audio has greatly improved from innovations in deep-learning sequence-to-sequence models. To investigate whether these innovations could enable similar improvements to speech decoding from ECoG signals, we revisited the dataset collected by that study, in which a participant with anarthria attempted to silently say sentences constructed from a 1,024-word vocabulary cued on a screen while neural activity was recorded from a 253-electrode ECoG array over speech sensorimotor cortex (Fig. 1a). We used this dataset to investigate whether offline decoding performance could be improved by modifying modeling approaches and feature engineering alone, without new data collection. We maintained the same training and testing sets from the original study, while also including a second test set that was not used in the original study.

**Figure 1:**
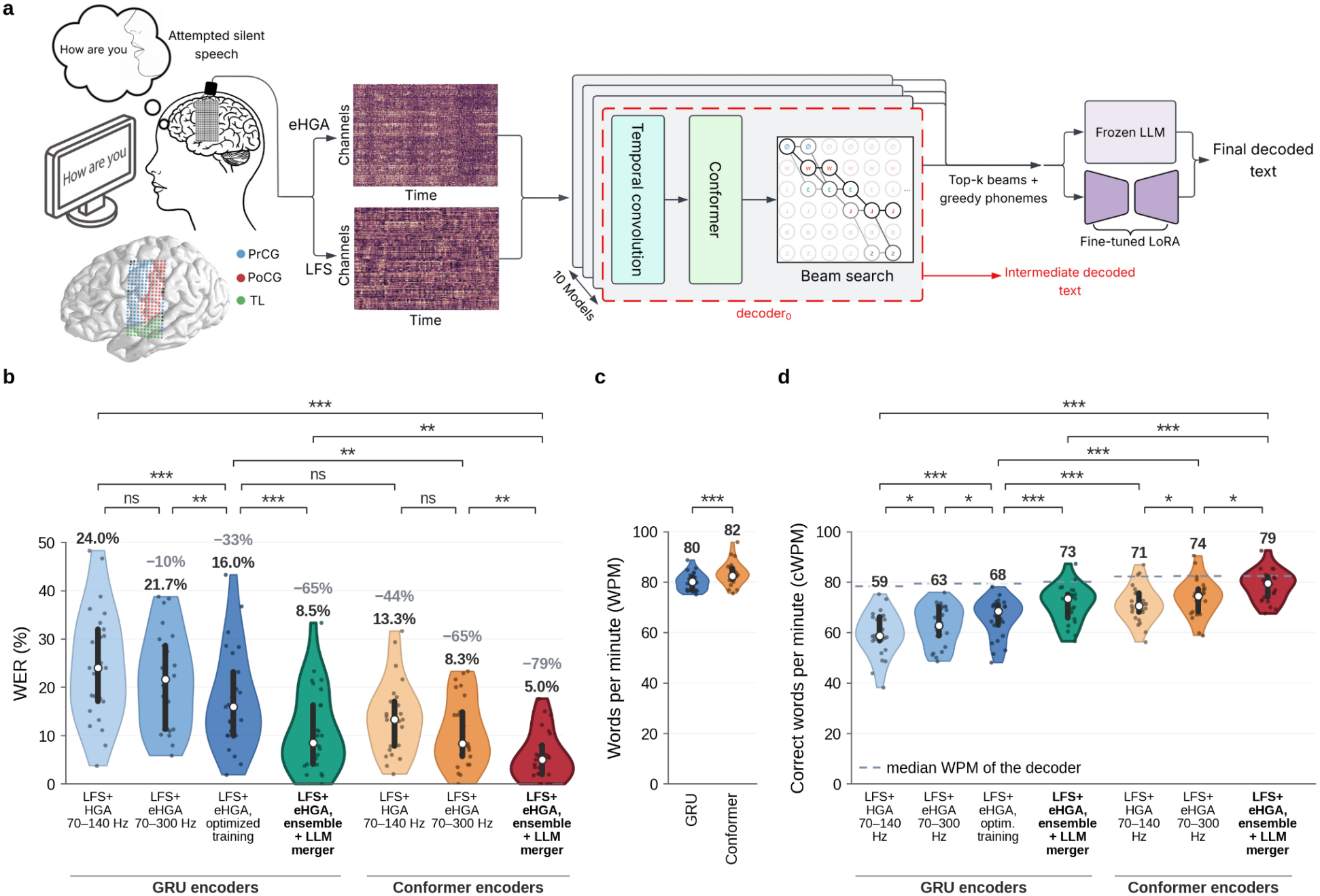
Optimizations to feature extraction and model architecture improve text-decoding performance. (a) Overview of silent speech task and revised decoding pipeline. The dataset used in this study was previously collected from a person with paralysis and anarthria due to brainstem stroke as she attempted to silently say prompted sentences^7^. She was implanted with a 253-channel ECoG array covering her left sensorimotor cortex, including precentral gyrus (PrCG, blue), postcentral gyrus (PoCG, red) and temporal lobe (TL, green). Raw neural data were processed into low-frequency signals (LFS, <16 Hz) and extended high-gamma activity (eHGA, 70–300 Hz). The neural features were then processed by an ensemble of decoders, wherein each decoder was composed of a convolutional front-end and conformer layers and was trained to map neural features to phoneme probabilities. A beam search with an n-gram language model then produced ranked candidate sentences (beams). The greedy phoneme sequences and top-k beams of all decoders in the ensemble were aggregated and provided in a prompt to a fine-tuned large language model (LLM) merger step that produced the final decoded text. The member of the ensemble with the highest performance on the validation set (denoted decoder_0_) was used as a baseline for single-decoder performance in subsequent panels and analyses. (b) Word error rate (WER) distribution across test pseudo-blocks for each configuration (specified by feature set and model architecture). (c) Words per minute (WPM) distribution across test pseudo-blocks for the optimized GRU (dark blue) and conformer (dark orange) models, using LFS and eHGA. (d) Correct words per minute (cWPM) distribution across test pseudo-blocks for each configuration. Median WPM for each configuration is shown as a dashed line. In b–d, hollow circles and black percentages depict medians, bars depict interquartile ranges, gray percentages convey change relative to the baseline decoder, and significance markers were determined using Wilcoxon signed-rank tests with Holm-Bonferroni correction across n = 25 pseudo-blocks (ns, not significant; *: p < 0.05; **: p < 0.01; ***: p < 0.001). In b and d, the left-most distribution depicts baseline performance from prior work with a decoding architecture based on gated recurrent unit (GRU) layers^7^, and all distributions except those involving the LLM merger report decoder_0_ performance.

As in the original study, we built decoders to map ECoG features to a sequence of phoneme probabilities using a neural network trained with the connectionist temporal classification (CTC) loss function. During inference, a beam search combines these phoneme probabilities with an n-gram language model to produce a ranked list of candidate sentences (beam hypotheses), where the top-ranked beam hypothesis is the decoder’s output. We found that performance could be significantly improved by modifying three components of the decoding architecture from the original study: 1) using an extended high-gamma activity (eHGA) frequency range of 70–300 Hz (instead of 70–150 Hz), 2) replacing the gated recurrent unit (GRU) module with a conformer module for decoding phoneme probabilities from neural data^17^, and 3) merging the outputs of an ensemble of decoders with a fine-tuned large language model (denoted the “LLM merger” step; Fig. 1a).

To arrive at this revised architecture, we investigated a series of improvements upon the original architecture, each of which decreased the word error rate (WER) beyond the baseline performance shown in the original study^7^. For each combination of input features, decoder architecture, and model and training-related hyperparameters, we trained 10 decoders with different random seeds. Throughout, we refer to the single decoder with the lowest WER on the validation set (5% of the training data) as decoder_0_ (Fig. 1a). We performed inference with decoder_0_ every 960 ms during the course of an utterance, producing intermediate predictions that were used in decoding-rate evaluations. We report results for either decoder_0_ or for the full modeling pipeline, which uses the LLM merger step to combine the outputs of all 10 decoders deployed as an ensemble. Unless stated otherwise, to control for variability introduced by diverse sentence lengths, reported WERs and words per minute (WPM) are calculated over test pseudo-blocks of 10 consecutive sentences within a recording session (n = 25 total, with one pseudo-block only containing 9 sentences), as in the original study.

Our reimplementation of the baseline architecture from the original study, which used a GRU module with a convolutional front-end trained on high-gamma activity (HGA, 70–150 Hz) and low-frequency signals (LFS, <16 Hz), exhibited a median WER of 24.0% over pseudo-blocks (Fig. 1b, first distribution). Across 10 seeds, this reimplementation had a mean WER of 23.7% (std. dev. 1.3%, range 22.0–26.5%; this range contains the original real-time performance of 25.5% WER). Replacing HGA features with eHGA (70-300 Hz) features reduced median WER to 21.7%, a 10% relative reduction (Fig. 1b, second distribution). The difference was not significant in WER (paired Wilcoxon signed-rank test (WSRT) p = 0.065, n = 25 pseudo-blocks), but it was significant in greedy phoneme error rate (PER) measured before the n-gram language model (30.5% vs. 26.9%; WSRT p = 0.037, n = 25; Supplementary Fig. 2a). Extensive hyperparameter optimization of the GRU architecture and training procedure further reduced WER to 16.0% (p = 0.009 vs. eHGA), 33% relative to the original decoder (Fig. 1b, third distribution, WSRT p = 3.3×10^-4^, n = 25). Replacing the GRU with a tuned conformer produced the largest single improvement: With LFS and the original HGA features, the conformer reached 13.3% WER (Fig. 1b, fifth distribution), lower than the optimized GRU with eHGA; this difference was not significant in WER (WSRT p = 0.065, n = 25), but was significant in greedy PER (18.5% vs. 22.7%, WSRT p = 1.2 × 10^-4^, n = 25; Supplementary Fig. 2a). With LFS + eHGA features, the conformer reached 8.3% WER (Fig. 1b, sixth distribution, WSRT vs. the optimized GRU p = 0.009, n = 25). Finally, merging the outputs of all 10 decoders with a fine-tuned LLM reduced WER for both architectures. For the optimized GRU, WER fell from 16.0% to 8.5%, a 47% relative reduction (Fig. 1b, fourth distribution; WSRT p = 2.4×10⁻⁴, n = 25). For the conformer, WER fell from 8.3% to 5.0%, a 40% relative reduction (Fig. 1b, last distribution; WSRT p = 0.009, n = 25). Overall, the final revised architecture using LFS + eHGA features, a conformer module, and LLM merging of an ensemble of decoders achieved a 79% relative reduction of WER from the baseline (WSRT p = 1.2×10^-4^, n = 25).

The improvements in WER were robust to the choice of training seed (Supplementary Fig. 1a). Across the 10 training seeds of each configuration, mean WER decreased from 23.7% (range 22.0–26.5%) for the original GRU to 20.6% (18.0–24.0%) with LFS + eHGA (exact permutation test, p = 0.0014, n = 10) and 15.3% (13.3–17.2%) with optimized training (p = 7.6×10^-5^ vs. eHGA). Mean WER was 11.1% (8.9–13.3%) and 9.8% (7.8–12.7%) for the conformer with HGA and eHGA (p = 7.6×10^-5^ vs. the optimized GRU in both cases). All 10 conformer LFS + eHGA seeds outperformed all 10 optimized GRU LFS + eHGA seeds.

To ensure that these large improvements in performance were not driven by idiosyncrasies of the original study’s held-out test set, we also evaluated all configurations on a distinct set of 259 sentences that were recorded the same day as the original test set but were not used in the original study. Performance on this alternative test set was comparable (Supplementary Fig. 1b). Mean WER on these trials was 20.4% (18.1–22.8%) for the original GRU, 17.9% (14.4–22.1%) with LFS + eHGA, 13.8% (10.6–16.2%) for the optimized GRU with LFS + eHGA, 9.4% (7.9–11.7%) for the conformer with LFS + HGA and 9.2% (7.9–11.0%) with LFS + eHGA. The LLM merger achieved a median WER of 6.7% (95% CI 4.7–8.2%) for the optimized GRU and 6.8% (4.1–8.2%) for the conformer ensemble, again a significant reduction compared with the WER of 13.0% (11.7–17.5%) and 8.3% (5.7–13.5%) achieved by decoder₀ (paired WSRT, n = 26, Holm-adjusted p = 3.6 × 10^-4^ and 2.1 × 10^-3^, respectively).

To probe whether these improvements in WER persisted when the vocabulary used to constrain beam search and train the n-gram model was enlarged, we repeated the vocabulary simulation from the original study with log-spaced vocabularies of 1,024 to 39,378 words (Supplementary Fig. 3). We retrained only the n-gram model for each larger vocabulary size. Conformer decoder_0_ performance was not significantly affected by the 38-fold larger vocabulary (median WER 8.3% at both sizes; 95% CI 6.0–14.3 at 1,024 words and 6.0–14.3 at 39,378 words; WER p = 0.32, CER p = 0.33). Performance with the conformer and LLM merger was similarly unaffected (5.0% (2.0–6.1) vs. 6.0% (2.0–8.1), p = 0.17). For the optimized GRU decoder_0_, WER and CER increased significantly (p = 0.035 for both; higher in 17 and 18 of 25 pseudo-blocks, respectively), although its median WER was similar (16.0% (10.0–19.6) vs. 15.5% (13.3–22.0)). With the LLM merger, this difference was mitigated (GRU ensemble, 8.5% (5.3–16.3) vs. 9.3% (6.0–14.5), p = 0.99).

Conformer-based decoders also enabled higher decoding rates. We estimated decoding rates by replaying the offline intermediate predictions of decoder_0_ through the silence detector used in the original study. The median decoding rate was 80.0 words per minute (WPM) for the optimized GRU and 82.4 WPM for the conformer (Fig. 1c; WSRT p = 7.1×10^-4^, n = 25). Replaying the original decoder (GRU, LFS + HGA features) in the same way gave 78.2 WPM (76.5–80.7), which is nearly equivalent to the 78.3 WPM measured with the real-time decoding system in the original study. Because speed only differed by a few percent between architectures, the gain in useful output came mainly from accuracy. Correct words per minute (cWPM) rose from 58.7 for the original decoder to 68.4 for the optimized GRU with LFS + eHGA (p = 1.3×10^-5^), 74.4 for the conformer with LFS + eHGA (p = 2.1×10^-5^ vs. the optimized GRU) and 79.4 with the LLM merger (p = 0.011 vs. the conformer alone; WSRT p = 6.0×10^-7^ vs. the original decoder, higher in all 25 pseudo-blocks; Fig. 1d).

### Conformer-based decoders demonstrate superior sample efficiency, sentence-level accuracy, and phonemic accuracy

To better understand the origins of performance improvements introduced by the conformer module, we first characterized the relationship between decoding performance and the amount of training data for both the optimized GRU- and conformer-based decoders. For five cumulative dataset sizes (2.0, 4.5, 7.1, 11.3 and 22.6 h, collected over 1, 3, 4, 6 and 12 days, respectively), we trained 10 decoders with different random initializations and evaluated them offline on the test pseudo-blocks. For this and all subsequent analyses (unless explicitly stated otherwise), we used LFS + eHGA features. For both decoders, WER decreased as a power law of the amount of training data (Fig. 2a, conformer in orange, GRU in blue, mean +/- std. dev. across model seeds), with log–log best-fit slopes of −0.66 for the GRU and −0.81 for the conformer (95% bootstrap CIs −0.68 to −0.65 and −0.86 to −0.76, respectively, across 20,000 resamples of 10 seeds at each data volume), corresponding to 37% and 43% lower WER per doubling of dataset size, respectively. The slopes differed significantly (p = 5.6×10^-7^, architecture × log-hours interaction in a log–log regression, n = 100 models). The conformer was more accurate at every dataset size, matching the GRU’s full-data WER with about 14 h (∼62%) of training data. Thus, despite having a larger number of trainable parameters (27.5 M) than the GRU-based decoder (18.4 M parameters), the conformer-based decoder was significantly more sample efficient.

**Figure 2:**
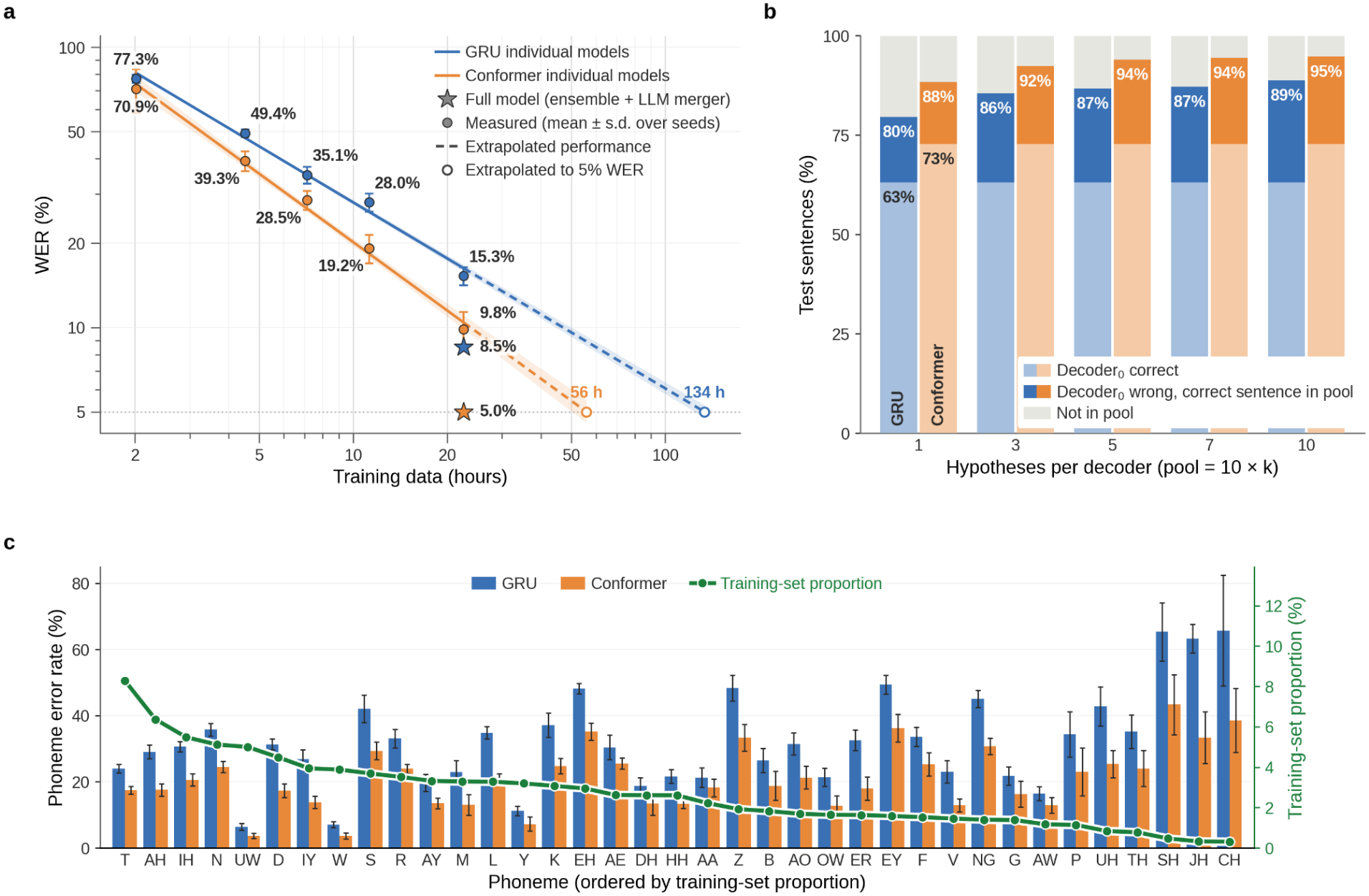
Conformer-based decoders demonstrate superior sample efficiency, sentence-level accuracy, and phonemic accuracy. (a) Relationship between test WER and hours of training data (log scale) by GRU-based (blue) and conformer-based (orange) decoders. Solid circles depict performance after beam search on outputs from individual decoders (mean +/- std. dev. across seeds). Stars depict WER after model ensembling and LLM merge. Solid lines depict power law fits to scatter points. Dashed lines and hollow circles depict extrapolations of best-fit lines to larger training-dataset sizes. (b) Bar plots of the percentage breakdown of test sentence trials into three categories as a function of the number of top-k hypotheses sampled per ensemble member (10 total models for each of GRU (blue) and conformer (orange)). The three categories were: trials in which the top beam from decoder_0_ was correct (light blue/orange; constant across k), trials in which the correct sentence was in the pool but was not the top beam from decoder_0_ (dark blue/orange), and trials in which the correct sentence was not contained in the pool (gray). (c) Bar plots of the greedy phoneme error rate of the GRU (blue) and conformer (orange) models (mean +/- std. dev. across seeds). Phonemes are ordered by their relative frequency in the training data (green line).

We found ensembling combined with the LLM merger also provided advantages for the sample efficiency of decoding. Extrapolating from power-law fits to results on real data (dashed lines in Fig. 2a), the conformer-based decoder would need, on average, 56 h of data (50–64 h 95% bootstrap CI) while the GRU-based decoder would require 134 h (124–145 h 95% bootstrap CI) to reach the 5% WER achieved by combining 10 conformer decoders with the LLM merger using the existing 22.6 h (Fig. 2a, stars).

As the capacity of the LLM merger step to correctly select the ground-truth sentence is limited by the quality of beam hypotheses present in the decoder ensemble, we next compared GRU vs. conformer-based decoders with respect to how frequently the correct ground-truth sentence was present in their respective ensemble beam-hypothesis pools. The top beam hypothesis from the GRU-based decoder_0_ and the conformer-based decoder_0_ was exactly correct (i.e., 0 WER) for 63% and 73% of sentences, respectively (Fig. 2b, light shading). Expanding to a 10-decoder ensemble with only the top hypothesis from each of the 10 decoders, the pool contained the correct sentence for 80% and 88% of sentences with the GRU and the conformer, respectively (Fig. 2b, dark shading, k = 1). This percentage rose to 86% and 92% with the GRU and the conformer, respectively, when considering the top 3 beam hypotheses per decoder (Fig. 2b, k = 3) and saturated at 89% and 95% with the GRU and the conformer, respectively, when considering the top 10 beam hypotheses per decoder (Fig. 2b, k = 10). For the conformer-based ensemble, this exceeded the best single decoder’s accuracy by 22 percentage points (95% vs. 73%): the pool contained the correct sentence for 81% of the sentences that decoder_0_ failed to decode correctly. Conformer-based ensembles therefore provided a higher-quality beam-hypothesis pool for the LLM merger to select from.

To compare the capacity of the GRU- and conformer-based decoders to extract phonemic information from neural features, we computed the phoneme error rate of greedy phoneme sequences from the 10 GRU-based and 10 conformer-based decoders for phonemes that occurred at least five times in the test set (37 of 39 phonemes, excluding /OY/ and /ZH/). In this analysis, we excluded insertions from the error rate so that each error could be assigned to a phoneme. The conformer-based decoders had a lower overall error rate than the GRU-based decoders (18.5% vs. 27.8%; exact permutation test across the 10 decoders per architecture, p = 1.1 × 10^-5^), and a lower error rate for all 37 phonemes (Fig. 2c, orange vs. blue bars; sign test p = 1.5 × 10^-11^). Error rate tended to decrease with how often a phoneme occurred in the training data (green curve in Fig. 2c, Spearman ρ = −0.39 for the GRU and ρ = −0.38 for the conformer, n = 37 phonemes; Holm-adjusted p = 0.036 for both, across the two tests). The GRU’s three highest error rates (63–66%) were associated with the rarest phonemes, CH, JH and SH, which each made up less than 0.5% of training phonemes. The conformer exhibited the largest absolute error-rate reduction over the GRU on these same phonemes (22–30 percentage points), though they still exhibited some of the highest conformer error rates (33–43%). Overall, the relative reduction in phoneme error rate by the conformer did not depend on phoneme frequency (ρ = 0.06, p = 0.72, n = 37). Rare phonemes therefore remained the hardest for both architectures, suggesting that adjusting data collection to increase the prevalence of rarer phonemes during training could further reduce errors.

### Large language model (LLM) merging of beam hypotheses significantly improves decoder accuracy

To combine the pool of candidate beam hypotheses obtained from an ensemble of neural decoders with the priors of natural language, we provided beam hypotheses and greedy decoded phonemes as a prompt to an LLM (Qwen3-8B) and instructed the LLM to produce the most plausible transcription. To fine-tune the LLM for this task, we trained a low-rank adaptation layer (LoRA) on 476 validation sentences (Fig. 3a). As in previous work^18^, the prompt for each sentence included not only each decoder’s beam-search hypotheses but also its greedy phoneme sequence, giving the LLM direct access to the neural decoder’s evidence from which the hypotheses were derived. Through fine-tuning, the LLM could learn the statistics of how phonemic errors made by the neural decoders related to word errors. In the subsequent analyses, we focus on results for LLM postprocessing (LLM merger) of the conformer-based decoder ensemble.

**Figure 3:**
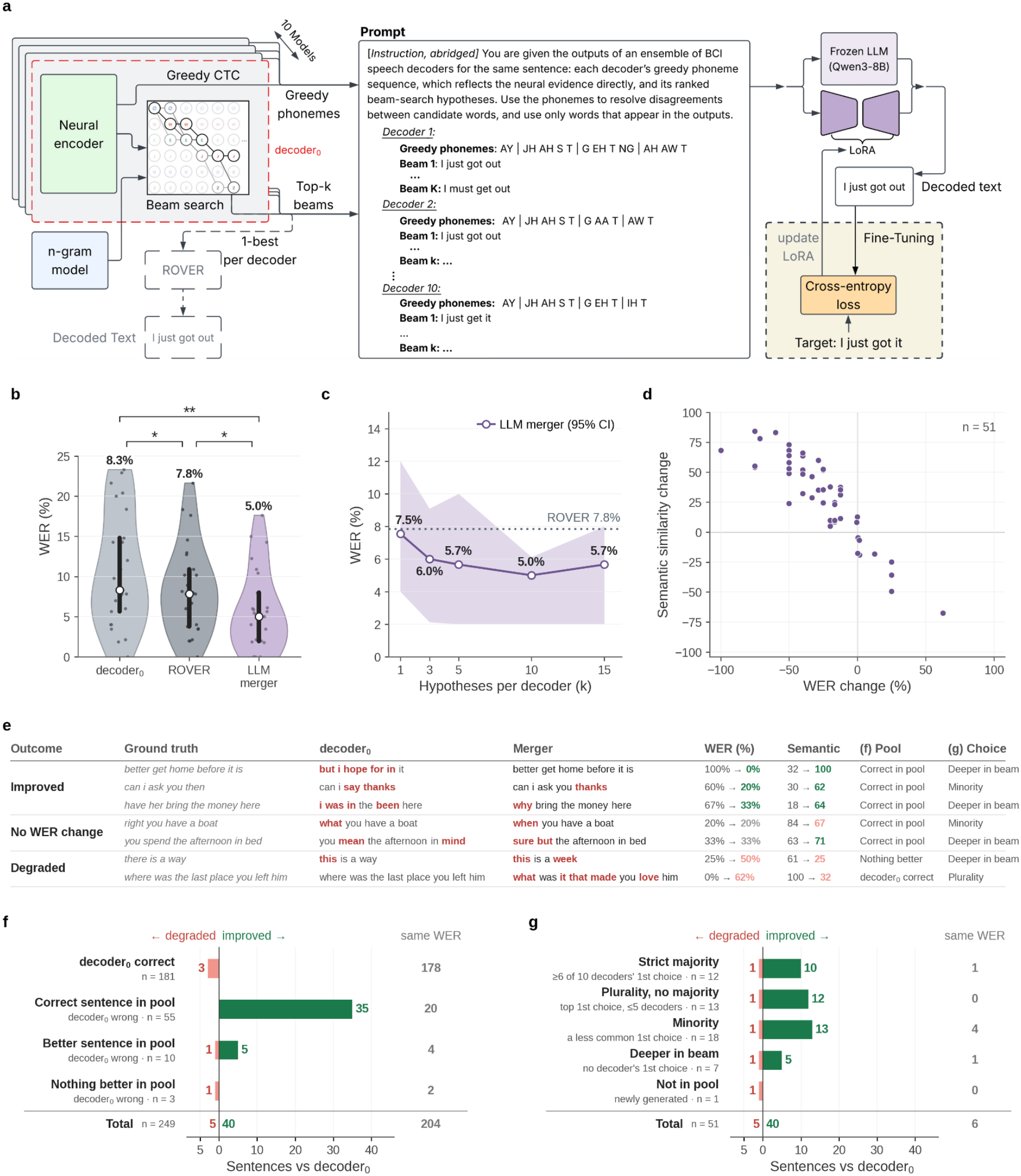
Large language model (LLM) merging of beam hypotheses significantly improves decoder accuracy. (a) Schematic of LLM merging of neural decoder outputs. A beam search with each decoder (re-weighted by an n-gram language model) produces many scored hypotheses. For lightweight postprocessing, the top beam (hypothesis) per decoder is aligned via the ‘recognizer output voting error reduction’ (ROVER) algorithm to produce decoded text by combining the top beams from each decoder using word-level voting. The greedy phoneme sequence along with the top-k beams per decoder are combined in a prompt to an LLM (Qwen3-8B) fine-tuned with low-rank adaptation (LoRA) on the validation set to produce the most plausible sentence from the candidates. decoder₀, the ensemble member with the best validation performance, serves as the single-decoder baseline. (b) Distribution of WER over test pseudo-blocks for decoder_0_ (light gray), ROVER (dark gray), and the LLM merger (purple). Hollow circles and black percentages depict medians, bars depict interquartile ranges, solid circles depict individual pseudo-blocks, and significance markers were determined using Wilcoxon signed-rank tests with Holm-Bonferroni correction across n = 25 pseudo-blocks (*: p < 0.05; **: p < 0.01). (c) Median WER after LLM merging as a function of the number of beam hypotheses per ensemble member provided in the prompt, with 95% bootstrap confidence intervals across pseudo-blocks. The dotted line depicts performance with ROVER. (d) Change in WER vs. change in semantic similarity for the 51 test sentences that had different outputs when using the LLM merger compared to only using decoder_0_. (e) Example test sentences for which the merger improved, did not change or degraded performance relative to decoder₀. (f) LLM merger outcomes on the test set categorized by cases where decoder_0_ output was already correct (top row), where the ground-truth sentence was contained in the hypothesis pool (second row), where an improvement (but not an exact match) to decoder_0_’s raw output was contained in the hypothesis pool (third row), and where no improved hypothesis (relative to decoder_0_’s output) was contained in the hypothesis pool (final row). (g) Breakdown of LLM merger outcomes for the changed sentences by whether the final decoded text was the top beam in a majority (top row), a plurality but not strict majority (second row), a strict minority (third row), or none (fourth row) of the ensemble members. For 1 test set sentence, the LLM generated output that did not coincide with any beam hypothesis (final row).

The LLM merger achieved a median WER of 5.0% (Fig. 3b, purple, 95% bootstrap CI 2.0–6.1%), a 40% relative improvement compared to the 8.3% WER observed with the top beams of decoder_0_ (Fig. 3b, light gray, 95% bootstrap CI 6.0–14.3%; WSRT p = 0.004, n = 25) and a 49% reduction from the average WER achieved by the top beams of each of the decoders in the ensemble (9.8%; WSRT p = 1×10^-5^, n = 25). These gains were not due to pooling the top beams of the ensemble alone, as the LLM merger also significantly outperformed ROVER (Recognizer Output Voting Error Reduction)^19^, a word-level vote over the decoders’ top hypotheses that does not use an LLM and which achieved a median WER of 7.8% on our dataset (Fig. 3b dark gray, median 95% bootstrap CI 4.0-10.2%; WSRT p = 0.014, n = 25). However, the merger’s accuracy did depend on how many hypotheses from each decoder within the ensemble it had access to. The results in Fig. 3b and Fig. 1 used 10 per decoder, and in Fig. 3c we plot the LLM merger WER vs. the number of hypotheses (k) included per decoder (purple, median with 95% bootstrap CI, n = 25). With k=1, the LLM merger has access to the same top beam hypotheses as ROVER, and WER was comparable (LLM merger: 7.5% vs. ROVER: 7.8%, dotted line in Fig. 3c, p = 0.19). WER for the merger decreased to 6.0% at k = 3 and 5.0% at k = 10, and did not improve further at k = 15 (5.7%; p = 0.29 vs. k = 10). Hypotheses ranked below the top 10 likely added little new information (the correct sentence was already in the pool for 95% of test sentences at k = 10) and instead lengthened the prompt with lower-quality alternatives (Fig. 2b).

To assess how the LLM characteristics affected performance, we measured WER while varying the size of the LLM and whether it was fine-tuned (Supplementary Fig. 6). When fine-tuned in the same way and given the same pool as the Qwen3-8B model, smaller (Qwen3-1.7B, 4B) and larger (Qwen3-32B) LLMs both outperformed decoder₀ alone (median WER 7.5%, 5.9% and 5.5%, respectively; WSRT, Holm-adjusted p ≤ 0.008, n = 25; Supplementary Fig. 6a). The smallest model was less accurate than the 4B and 32B models (Holm-adjusted p = 0.031 for both), and showed a trend relative to 8B (p = 0.15; raw p = 0.036), but increasing the model size beyond 4B gave no further significant improvement. By contrast, without fine-tuning, the Qwen3-8B merger never improved beyond the performance observed with ROVER (8.0% vs. 7.8% at k = 1–5) and became worse as the pool grew (8.8% at k = 10, 9.8% at k = 15). This is the opposite of the fine-tuned merger’s trend in Fig. 3c (per-block slope of WER against log₂ k: +0.23 versus −0.36 percentage points per doubling of k; WSRT, p = 7.5×10^-4^; Supplementary Fig. 6b). Averaged over k = 1–15, fine-tuning significantly lowered WER relative to the zero-shot model (WSRT, p = 2.3×10^-4^, n = 25).

To better understand how the LLM merger improved performance, we compared its outputs with those of decoder₀ sentence by sentence. Decoder₀ transcribed 181 of the 249 test sentences correctly and made at least one word error in the other 68 sentences (27%). Of these 68 sentences, the merger fully corrected 31 (46%), reduced the WER of 9 (13%), left 26 unchanged (38%), and raised the WER of 2 (3%). Overall, the number of perfectly decoded sentences rose from 181 (73%) to 209 (84%). Changes in WER were highly correlated with changes in semantic similarity to the ground truth (Spearman ρ = -0.87, p = 6×10⁻^17^, n = 51; Fig. 3d): every decoded sentence with reduced WER moved closer in meaning to the reference and every decoded sentence with increased WER moved further away, whereas changes that did not alter WER moved meaning in both directions. Fig. 3e shows representative examples. The merger can improve outputs by selecting hypotheses that no decoder ranked first (rows 1 and 3), change the meaning of an output without changing its WER (middle rows; compare Fig. 3d), and, rarely, replace a correct decoder₀ output with a plausible but incorrect sentence (last row).

Further investigation into how the LLM merger produced its final outputs revealed that it improved performance most when the correct sentence was already in the beam-hypothesis pool. Of the 68 sentences decoder₀ incorrectly decoded, the pool contained the correct transcript for 55, and the merger improved 35 of these and degraded none (Fig. 3f, second row). When the pool held only a partially better hypothesis (i.e., a hypothesis with a nonzero WER that was lower than decoder_0_’s top beam), the merger improved 5 of 10 (Fig. 3f, third row). When nothing in the pool had a lower WER than decoder_0_’s top beam, it improved none and degraded 1 of 3 (Fig. 3f, last row). Notably, of the 181 sentences decoder_0_ correctly decoded, the merger degraded only 3 (Fig. 3f, first row).

Complementary to our finding that including many hypotheses per ensembled decoder both improved the quality of the hypothesis pool (Fig. 2b) and improved LLM merger performance up to 10 hypotheses per decoder (Fig. 3c), we found that sentences for which the merger improved WER relative to decoder_0_ were selected from diverse locations within the pool. WER was improved over decoder_0_ for 10 of 12 instances where the merger’s output was the top hypothesis for a strict majority of ensemble decoders (Fig. 3g, first row), 12 of 13 instances where the merger output was the top hypothesis for a plurality, but not majority, of decoders (Fig. 3g, second row), and 13 of 18 instances where the output was a top hypothesis for only a minority of decoders (Fig. 3g, third row). Merger outputs that selected hypotheses found only deeper in the hypothesis pool (i.e., beams that were not the top hypothesis for any decoder) were rarer but still a source of improvements over decoder_0_ in 5 of 7 instances (Fig. 3g, fourth row). The LLM merger therefore does more than vote: 30 of its 40 improvements were sentences that fewer than six decoders ranked first, and 18 were not even the most common first choice. Over the entire test set, the merger generated a sentence not contained anywhere in the pool only once (Fig. 3g, last row), consistent with its instructions to use only words that appear in the decoders’ outputs.

### Text-decoding performance scales with electrode count

To assess the importance of electrode count on performance, we next subsampled the extant ECoG grid into subsets of electrodes and then, for each subset, retrained and re-evaluated models only using neural signals from electrodes in that subset. From these results, we also extrapolated to larger electrode counts as a suggestive measure of potential future gains in performance that could be achieved with higher-channel-count ECoG arrays.

Specifically, we retrained decoders on subsets of the 253 electrodes selected in three ways: 1) evenly spaced removal of electrodes that increased electrode spacing but preserved coverage area (32, 72 and 127 electrodes; Fig. 4a, d); 2) uniform cropping of the grid that preserved electrode spacing but decreased coverage area (35, 55 and 105 electrodes; Fig. 4b, e); and 3) a random selection of electrodes using Poisson disk sampling that enforced a minimum distance between selected electrodes, but otherwise affected both electrode spacing and coverage area (32, 72 and 127 electrodes; Fig. 4c, f). For each subset, we trained 10 decoders with different random seeds on the same training set used in other analyses, and then measured greedy pseudo-block PERs and WERs associated with each decoder’s top beam hypothesis. Finally, we averaged PERs and WERs across these 10 decoders (i.e., in contrast to prior results, we do not report performance for decoder_0_ only). We also report the WER that results from an LLM-merge of the 10 decoders operating as an ensemble. We fine-tuned the LLM merger separately for each electrode subset on the same validation set described previously.

**Figure 4:**
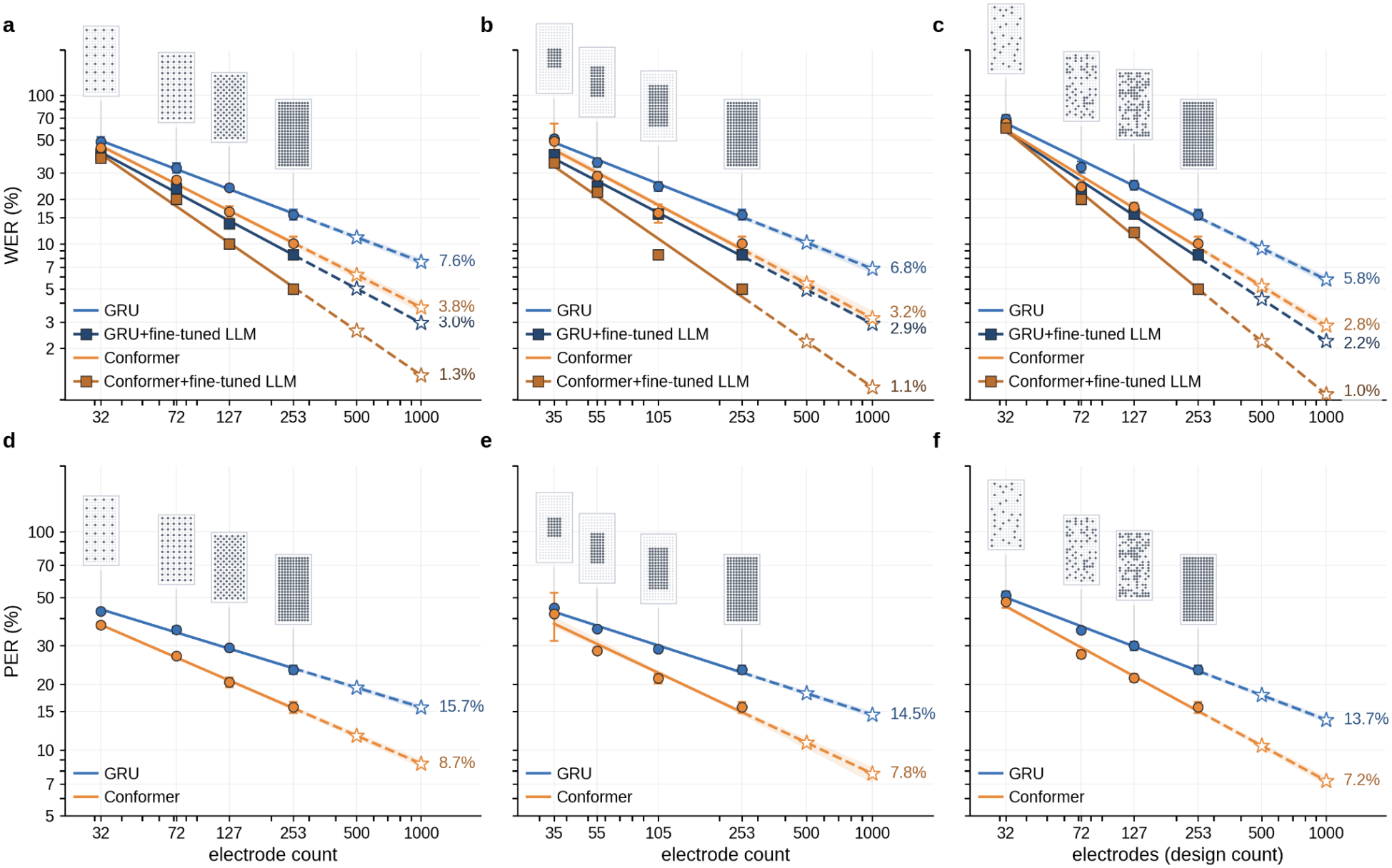
Text-decoding performance scales with electrode count. (a–c) WER vs. electrode count (log-log scale) for three ways of subsampling the electrode array (inset icons): evenly spaced grids of decreasing density (a), contiguous sub-arrays of fixed density (b) and Poisson-disk subsets (c). Each circle shows the mean WER across 10 decoders (training seeds) for the GRU (blue) and conformer (orange), where each decoder’s WER is its median across the 25 test pseudo-blocks. Error bars depict ±1 std. dev. across decoders. Dark blue (orange) square scatter points depict median pseudo-block WERs of GRU (conformer) ensemble with LLM merger. Blue/orange lines are best fits to the corresponding scatter points. Dashed lines and stars extrapolate to larger electrode counts exceeding the 253 electrodes present in the study device. (d–f) Corresponding greedy phoneme error rates (PER) for each subsampling approach taken in (a–c).

For both GRU- and conformer-based decoders and all three subsampling strategies, we observed that error rates fell as a power-law function of electrode count (Fig. 4; linear trends on a log-log scale). With evenly spaced subsets, WER (PER) fell from 48.7 ± 3.6% (43.2 ± 1.0%) at 32 electrodes to 15.8 ± 1.3% (23.3 ± 1.1%) at the full grid density for GRU-based decoders (Fig. 4a, d, blue circles), and from 44.3 ± 4.7% (37.4 ± 1.2%) to 10.1 ± 1.1% (15.7 ± 0.9%) for conformer-based decoders (Fig. 4a, d, orange circles; median pseudo-block error rate of each model, mean ± s.d. across 10 model seeds). When using the LLM merger on the 10-decoder ensemble, WER fell from 40.4% at 32 electrodes to 8.5% at the full grid density for the GRU-based decoders (Fig. 4a, dark blue squares) and from 37.7% to 5.0% for the conformer-based decoders (Fig. 4a, dark orange squares). The other two subsampling strategies showed the same trends. Uniform cropping gave similar error rates at comparable electrode counts (WER 50.9 ± 2.4% for GRU and 48.9 ± 15.3% for conformer at 35 electrodes), whereas Poisson disk sampling gave higher error rates at the smallest subset (WER 69.0 ± 4.2% and 64.8 ± 3.9% at 32 electrodes) and similar error rates at 72 and 127 electrodes.

To quantitatively assess the impact of electrode count on error rate, we fit power-law functions to each set of scatter points (solid blue/orange lines on log-log axes within each panel of Fig. 4). The conformer’s fitted power-law exponent was larger than the GRU’s for every subsampling scheme. WER log-log slopes were −0.72 (evenly spaced subsets, Fig. 4a), −0.78 (uniform cropping, Fig. 4b), and −0.88 (Poisson disk sampling, Fig. 4c) for the conformer-based decoders, vs. −0.54, −0.58, and −0.70 for the GRU-based decoders. Similarly, PER log-log slopes were −0.43 (evenly spaced subsets, Fig. 4d), −0.47 (uniform cropping, Fig. 4e), and −0.53 (Poisson disk sampling, Fig. 4f) for the conformer-based decoders vs. −0.30, −0.32, and −0.37 for the GRU-based decoders. These differences were statistically significant in the case of both WER (Holm-adjusted p = 9.7 × 10^-10^, 1.5 × 10^-5^ and 6.8 × 10^-6^ for Fig. 4a–c) and PER (p = 2.9 × 10⁻^15^, 1.6 × 10^-6^ and 1.6 × 10^-13^ for Fig. 4d, e, f; t-test of the interaction between architecture and log-electrode-count in a linear regression, n = 80 decoders per scheme). LLM merging further steepened the scaling: for both architectures and all three schemes, the merger WER decreased more steeply with electrode count than single-decoder WER (merger vs. single-decoder slopes −0.77 vs. −0.54, −0.76 vs. −0.58 and −0.94 vs. −0.70 for the GRU, and −0.99 vs. −0.72, −1.02 vs. −0.78 and −1.18 vs. −0.88 for the conformer; Holm-adjusted p ≤ 0.046, bootstrap over test pseudo-blocks and decoder seeds).

Extrapolating from these fits, a 1000-electrode array would have reached a WER of 1.0–1.3% for the conformer (2.8–3.8% with a single decoder) and 2.1–3.0% for the GRU (5.8–7.6% with a single decoder), depending on the subsampling scheme (Fig. 4a–c, rightmost stars). These results indicate that the conformer-based decoders are better able to make use of the scaling of data with additional electrode count and further suggest that the performance of ECoG-based neuroprostheses can be improved by increasing the electrode count.

## Discussion

As speech neuroprostheses mature towards clinically viable solutions, potential end users consistently rate performance (accuracy foremost, but also speed) as critical to driving willingness to adopt the technology over existing commercially available assistive technologies^14^. Here, we show that ECoG recordings can capture sufficient information from the brain to drive neuroprosthetic text decoding at very high accuracy (5.0% WER) and at a communication rate approaching naturalistic speech (82.4 WPM), despite the user’s anarthria and lack of vocal output. This represents an approximately five-fold reduction in WER compared to the prior approach^7^, enabled by improved feature engineering and modernized decoding approaches. Together, these results provide useful insights for designing effective speech neuroprostheses and add to growing evidence of their clinical feasibility.

Previous studies using ECoG for neuroprosthetic applications have often only looked at spectral content up to 150 or 170 Hz as part of the canonical high-gamma band^7,15,20,21^, with relatively few studies investigating the use of higher-frequency content for decoding speech^22^ or hand-motor movements^23^. Here, we highlight the utility of expanding feature preprocessing to include spectral content up to 300 Hz, despite the inverse power-law scaling observed in the spectrum of ECoG data^24^. Although a thorough characterization of the information contained in the 150–300 Hz frequency range is beyond the scope of this study, we encourage researchers to include this spectral content in future analyses and decoding pipelines. Additionally, because behavior-related modulation and the broadband background spectrum are proportionally attenuated^24^, the amount of information recoverable from higher frequencies depends on the instrumentation noise of the neural interface. Therefore, our findings may inform acceptable noise floors for the amplifiers and electrodes of future ECoG-based devices.

Many sub-disciplines of machine learning have advanced significantly by borrowing improved modeling techniques from other fields, such as how hidden Markov models transformed speech recognition in the pre-deep-learning era^25^. Analogously, we found that neuroprosthetic text decoding could be improved by borrowing two key innovations from the fields of speech and language processing. First, the conformer architecture enhanced performance in the field of speech recognition due to its capacity to model both short- and long-range temporal patterns in the acoustic inputs^17^. Like acoustic data, neural data encodes useful speech-related information in both short-range (e.g., phoneme- and word-level) and long-range (e.g., sentence-level and beyond) temporal patterns, motivating the use of conformers for neural decoding^26^. Second, large language models (LLMs) have revolutionized machine learning capabilities in language processing tasks. In this study, as in prior work^18^, we found that they were highly capable of reasoning over neural-decoding outputs to produce final decoded text. As modeling approaches for speech, language, time series, and other types of data improve, we anticipate that the performance of neuroprosthetics will continue to improve in parallel by adapting them for neural decoding.

A major limitation of this study is the use of a relatively small dataset from only a single participant. Although simulations with larger vocabulary sizes were favorable (Supplementary Fig. 3), proving generalizability to an open vocabulary requires a dataset spanning more lexically diverse sentences. Separately, in this implementation, we did not implement strict safeguards to prevent LLM hallucination. Although hallucination only occurred for exactly one test sentence (Fig. 3g), future implementations should implement explicit algorithmic or usability-related mitigators to improve user agency^27^. Finally, this work was done entirely offline; it is important that our approach be tested during online use (ideally with multiple participants) to fully understand its feasibility for practical real-world applications.

This work constitutes, to our knowledge, a new benchmark for text decoding from ECoG-based neuroprosthetics that can be used for comparisons with other studies and recording modalities^10^. We expect, however, for this new, upper bound in performance to eventually be surpassed. While we achieved this improvement entirely through algorithmic modifications, increasing the size and diversity of training data is an effective way to improve the efficacy and generalizability of deep-learning models. This has been shown in many sub-disciplines of machine learning^28^, including within neural decoding^26,29,30^, illustrating a viable path towards even higher performance as more participants enroll in clinical studies. Additionally, improvements to hardware constitute a separate path towards better performance. Consistent with prior neuroprosthetic work^8^, our findings suggest that increasing electrode counts should lead to further reduction in error rates (Fig. 4). As more sophisticated algorithms and hardware are explored, a key focus remains to safely and effectively translate the technology into clinically viable speech neuroprostheses.

## Acknowledgments

We thank the study participant “Bravo-3” for her contributions to and cooperation in the original work, the authors of the original study, and Yoon Woo Byun for reviewing the manuscript and leaving feedback.

For this work, the National Institutes of Health (grant NINDS U01DC018671) supported Z.L. and E.C.

## Author contributions

| **Topic** | **EM** | **ZL** | **AK** | **DM** | **EC** |
|---|---|---|---|---|---|
| Conceptualization |  |  |  | ✓ | ✓ |
| Project leadership |  |  |  | ✓ |  |
| Scientific decision-making | ✓ | ✓ | ✓ | ✓ |  |
| Methodology | ✓ | ✓ | ✓ |  |  |
| Experimental / technical design | ✓ | ✓ | ✓ | ✓ |  |
| Investigation | ✓ | ✓ |  |  |  |
| Validation | ✓ | ✓ |  |  |  |
| Data curation | ✓ | ✓ | ✓ | ✓ |  |
| Visualization | ✓ | ✓ | ✓ |  |  |
| Writing – original draft | ✓ | ✓ | ✓ | ✓ |  |
| Writing – review and editing | ✓ | ✓ | ✓ | ✓ | ✓ |
| Supervision |  |  | ✓ | ✓ | ✓ |
| Funding acquisition |  |  |  |  | ✓ |

## Methods

### Participant

The study participant is a woman with quadriplegia and anarthria due to brainstem stroke who enrolled in the BRAVO clinical trial (ClinicalTrials.gov; NCT03698149) at the age of 47. The study was conducted under University of California, San Francisco Institutional Review Board approval and an FDA investigational device exemption, with informed consent^7^. She underwent implantation in September 2022. Recordings in the source study were acquired during 2022 at her residence.

### Neural recordings

Neural signals were recorded with a 253-contact subdural electrocorticography (ECoG) array over the left sensorimotor and superior temporal cortex (Fig. 1a). Electrodes had 1-mm recording contact diameter and were arranged in a square lattice with 3-mm center-to-center spacing. The array was connected to a Blackrock CerePlex E256 acquisition system^7^. Neural signals were acquired and digitized at 1-kHz sampling.

### Signal processing and feature extraction

To preprocess the neural data, we first used common-average referencing and then applied the short-time Fourier transform (STFT) to extract high-gamma activity (HGA) or extended high-gamma activity (eHGA). For the STFT, we used a 64-ms Hann window and a 30-ms stride, resulting in a feature sampling rate of ∼33.33 Hz. Within each window, we computed HGA as the average of the absolute value of the Fourier transform across 5 frequency bins centered at 78.125, 93.75, 109.375, 125.0, and 140.625 Hz. For eHGA, we also included 10 further bands in this average, with center frequencies at 156.25 to 296.875 Hz and spaced 15.625 Hz apart. In parallel, we also computed low-frequency signals (LFS) by low-pass filtering using a fifth-order Bessel filter with a 16-Hz rolloff and downsampling to the STFT-derived feature rate (∼33.33 Hz). We separately z-scored each feature for each electrode using a trailing 30-s window. We concatenated HGA or eHGA with LFS to yield 506 input features (253 electrodes × 2 feature types) at the feature rate. The STFT feature pipeline used here differs from the analytic-amplitude preprocessing described in the original study^7^.

### Task design and dataset

In each trial, a sentence was displayed on a screen, followed by a brief visual countdown and then a visual go cue. At the go cue, the participant attempted to silently articulate, or “mime”, the sentence. The source study used sentences from a fixed 1,024-word vocabulary intended to cover more than 85% of conversational English, assembled from the NLTK Twitter and Cornell movie-dialogue corpora^7^.

We performed all analyses offline on these previously recorded data; the neural decoders and LLM merger we evaluated did not provide real-time feedback to the participant. The training corpus comprised 9,506 trials acquired across 12 recording days over a 13-day period, covering 9,406 unique sentences, with 100 sentences recorded twice. Of 9,506 trials, we used 9,030 trials to train the neural decoders and 476 trials for validation. The primary test set comprised 249 trials from closed-loop blocks. A second evaluation set contained 259 trials from a separate session acquired earlier on the same day as the primary test recording; this second evaluation set is the only dataset in this study that was not also used in the original study.

### Decoder architecture and training

The neural decoders predict phoneme sequences from two features per electrode. Trials span 1 s before to 8 s after the go cue, yielding a nominal 9-s feature window. After temporal cropping and augmentation, a convolutional front-end followed by a sequence encoder produces probabilities over 41 CTC classes: 39 ARPABET phonemes, a silence/word-boundary symbol (|), and a blank symbol. Connectionist temporal classification (CTC) marginalizes over possible frame-to-label alignments, enabling training without phoneme onset labels^31^.

### Convolutional front-end

The gated recurrent unit (GRU) based models use one convolutional layer with kernel size and stride 4 (reducing the sampling rate input to the GRU to 8.33 Hz) and map the feature dimension to 500 (baseline) or 512 (optimized GRU) latent features. The conformer-based model front-end uses two convolutional layers: the first with kernel size 5 and stride 4 mapping the feature dimension to 512 channels, and the second with kernel size 5 and stride 1 mapping 512 channels to 512 channels. During training, the convolutional front-end is followed by channel dropout (0.4 for the GRU models and 0.2 for the conformer).

### GRU module

We adapted the GRU-based decoder from the original study^7^. The convolutional front-end was followed by three bidirectional GRU layers with 500 hidden units per direction and a linear projection to the 41 output classes. We trained the network with a CTC loss function and an auxiliary word-count classification loss with weight 0.1. We used AdamW with a constant learning rate of 10^-3^ and weight decay of 10^-5^ for 100 epochs with a batch size of 64 per GPU across four GPUs (resulting in an effective batch size of 256). Detailed architectural and training settings are provided in Supplementary Tables S1 and S2.

### Optimized GRU module

The optimized GRU configuration consisted of four bidirectional GRU layers with 512 hidden units per direction (18.4 million parameters) and used LFS and eHGA features. We trained this configuration for 100 epochs with a one-cycle learning-rate schedule with a 10 epoch warm-up period from 4×10^-5^ to 10^-3^, followed by cosine decay to 4×10^-7^. The batch size was 96 per GPU across four GPUs, yielding a global batch size of 384. We clipped gradient norms larger than 10^-4^. Detailed architectural and training settings are provided in Supplementary Tables S1 and S2.

### Conformer module

To test an alternative sequence-to-sequence architecture, we replaced the GRU module with a conformer^17^, which combines self-attention to capture global context with depthwise convolution to capture local structure. In this architecture, a 2-layer convolutional front-end was followed by 6 conformer blocks (model dimension 512, 8 attention heads, feed-forward dimension 1,024, convolution kernel size 7; 27.5 M parameters). Self-attention used learned relative positional biases (up to 200 frames) rather than absolute positional encoding. We added three regularizers: stochastic depth (layer-drop probability increasing linearly to 0.4 at the last block), an intermediate CTC loss after block 2 (weight 0.3), and in-model augmentations applied to the input (piecewise time warping, time masking with a learned mask vector, and whole-electrode masking). The conformer blocks were followed by layer normalization and a linear projection to the 41 output classes. We optimized this architecture for 150 epochs with AdamW (weight decay 10^-3^) and a one-cycle schedule (15 epochs warm-up from 5×10^-5^ to a peak learning rate of 5×10^-4^, then cosine decay to 5×10^-7^) with batch size 32. We clipped gradient norms larger than 1.0 and took an exponential moving average of weights (decay rate 0.999). Detailed architectural and training settings are provided in Supplementary Tables S1 and S2.

### Data augmentation

We applied various random augmentations to the training data. Temporal jitter, time warping, additive input noise, channel offset, and gain scaling exposed the decoder to variation in the timing and amplitude of neural features. Blackout zeroed out features for parts of the trial, while whole-electrode masking removed both feature channels from each selected electrode for the full trial. Time masking replaced sections of the trial with a learned masking vector. Not all augmentations were used for every decoder: channel offset was used only for the GRU decoders, blackout for the GRU and the conformer, and time warping, time masking and whole-electrode masking only for the conformer. The full list and exact numerical settings are provided in Supplementary Table S3.

### Beam search and language modeling

We decoded phoneme probabilities using a lexicon-constrained CTC-style beam search implemented through torchaudio/flashlight^32,33^ and a 5-gram word language model trained with KenLM^34^ on the 18,284 sentences eligible for the 1,024-word-General corpus before pruning^7^. As in the original study, the corpus contains all sentences in the dataset. The lexicon contained phonetic decompositions of each vocabulary word obtained from CMUdict via g2p-en (https://github.com/Kyubyong/g2p) with stress markers removed. To score each beam increment Δ*W* given neural features *X* and the beam prefix *W*, we combined the neural decoder score *S_neural_* with the score obtained from a 5-gram language model (*S_n_*_−*gram*_), weighted by α, and a word-insertion score, weighted by β:

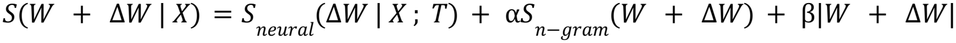

Here, |*W*| is the number of complete words in *W* and *T* is the temperature used to scale neural decoder logits. When calculating phoneme error rates (see error rates section) and prompting the LLM merger (see LLM prompt section), we also made use of the greedy phoneme decoding path, which selects the most probable phoneme at each time step and then collapses repeated phonemes and CTC blank tokens.

The values of T, n-gram model weight α and word-insertion score β were jointly selected by the lowest mean validation word error rate (WER, see error rates section) across three training seeds (Supplementary Fig. 4). The LFS + HGA GRU-based decoder baseline retained T = 1, as in the original study, as did the optimized GRU-based decoder, while the conformer-based decoder used T=2. The final selected decoding parameters are summarized in Supplementary Table S4.

During beam search, we retained a fixed number of candidate beams after merging duplicate neural alignments. To estimate how much accuracy could be gained from widening the beam search, we swept the beam width from 500 to 200,000 for every decoder configuration, with α, β and T fixed (Supplementary Fig. 5). All reported results use a beam width of 10,000, at which point we observed performance to saturate.

### Decoder ensembling and LLM merger

We combined independently trained neural decoders to expose complementary hypotheses to a large language model merger. This approach builds on ensembling of independently trained networks^35^, LLM merging of ensemble hypotheses in speech decoding^36–38^ and the use of transcript candidates with phoneme evidence for LLM-based error correction^18^.

### Decoder ensembling

We trained 10 decoders of each architecture that were identical except for the random seed, which controlled the initialization of weights and ordering of training batches across epochs. At inference, each decoder ran beam search independently and contributed its top-k word-level beam hypotheses plus its greedily decoded phoneme sequence (i.e., the neural decoder’s most probable phoneme per frame, with no language model or word-insertion-based re-weighting) to a shared candidate beam hypothesis pool. For each configuration, we selected the best decoder by the validation WER of its top beams and refer to this decoder as decoder_0_ throughout the results. Unless stated otherwise, results involving the ensemble hypothesis pool use 10 hypotheses per trial per decoder within the ensemble.

### ROVER baseline

We used unweighted Recognizer Output Voting Error Reduction (ROVER)^19^ as a baseline, LLM-free approach to combining the highest-ranked word transcript from each of the 10 neural decoders. ROVER operates in two sequential phases: iterative alignment and sequence voting. During alignment, decoders are assigned an ordering, beginning with decoder_0_. Each subsequent decoder’s transcript within this ordering is iteratively aligned to previous decoder transcripts through the insertion of null tokens at locations of insertions or deletions. During sequence voting, a final transcript is obtained by selecting the most frequent token at each position across the aligned transcripts. Locations where a null token was most common are omitted from the final output, and ties are resolved by choosing the token provided by decoder_0_’s transcript.

### LLM prompt

We prompted the LLM with a fixed system message followed by a list of each decoder’s greedily decoded phoneme sequence and top beam hypotheses ordered by their scores. We included the greedy phoneme sequence to provide the LLM with information about the neural decoder outputs without influence from the n-gram model. The prompt requested a lowercase sentence without punctuation and discouraged generation of words absent from the hypotheses. Free generation could nevertheless potentially produce a sentence outside the supplied hypothesis pool. The system instruction and an illustrative user message are shown below.

#### System message

“You merge the outputs of an ensemble of brain-computer-interface speech decoders. Several independently-trained decoders each transcribed the same short English sentence from neural activity. For every decoder you see two things. First, its greedy acoustic phone decode: a language-model-free, noisy estimate of the phones that decoder heard (’|’ marks word boundaries). It may contain phone substitutions, insertions or deletions, but it is the direct acoustic evidence. Second, that decoder’s ranked beam-search word hypotheses: beam 1 is its most likely transcript under a word language model and later beams are lower-confidence alternatives from the same decoder, not separate decoders. The language model can replace what was acoustically decoded with a more plausible word, so use the greedy phones to check which candidate words are acoustically supported, especially where decoders or beams disagree on a word. Prefer higher-ranked beams and words many decoders agree on unless the greedy phones clearly support an alternative. The sentences are everyday English from a small fixed vocabulary, so build your answer from words that appear in the decoder outputs and do not introduce new or unusual words. Answer with only the lowercase sentence, no punctuation.”

#### User message

Decoder outputs (per decoder: greedy acoustic phones, then ranked beam hypotheses; beam 1 = most likely):

Decoder 1:

greedy phones: JH AH S T | L UH K | AY | AO L | DH IY Z | P IY P AH L

beam 1: just look at all those people

beam 2: just look at all these people

beam 3: just look at these people

Decoder 2:

greedy phones: JH AH S T | L UH K | AE T | AO R | DH OW Z | P IY P AH L

beam 1: just look at all those people

beam 2: just look at all these people

beam 3: i just look at all those people

…

Answer:

### LLM fine-tuning

We used Qwen3-8B^39^ as the merger, fine-tuned using low-rank adaptation (LoRA)^40^, keeping the base model weights frozen in 4-bit (NF4) quantization (QLoRA). We applied LoRA adapters (rank 16, α = 16, dropout 0.05) to all attention (q, k, v, o) and MLP (gate, up, down) projection matrices. We built training examples from 476 validation utterances, each consisting of a prompt containing the outputs of the 10 decoders, followed by the corresponding ground-truth sentence as the target. We trained the LoRA adapter using token-level cross-entropy loss on the target tokens only (teacher forcing; prompt tokens were masked from the loss). We repeated each example six times, shuffling the order of decoders within the prompt each time (2,856 total training examples). We trained for one epoch (batch size 3 and 2 gradient-accumulation steps) using 8-bit paged AdamW (learning rate 1 × 10^-4^, linear decay, 5 warm-up steps, weight decay 0.01, gradient clipping at 1.0) in bfloat16 with a maximum sequence length of 4,096 tokens. We saved adapter checkpoints every 80 optimizer steps, and took the element-wise average of the LoRA weights of all saved checkpoints to obtain the final adapter. All hyperparameters are listed in Supplementary Table S5.

To examine the effect of model size, we fine-tuned Qwen3-1.7B, 4B, 8B and 32B with the same procedure on the outputs of the 10 conformer LFS + eHGA decoders and evaluated them on the test set (Supplementary Fig. 6a). To examine the effect of the number of hypotheses per decoder (*k* = 1, 3, 5, 10 and 15), we fine-tuned a separate Qwen3-8B adapter for each *k* and compared it with the zero-shot model, which uses the same base model, prompt and candidate pools without an adapter (Supplementary Fig. 6b).

### Simulated larger vocabularies

As in the original study^7^, we simulated larger vocabularies offline with nested, log-spaced vocabularies of 1,024, 1,506, 2,270, 3,419, 5,152, 7,763, 11,696, 17,621, 26,549 and 39,378 words. We constructed a corpus consisting of tweets from NLTK Twitter samples (30,000 total tweets)^41^ and utterances from the Cornell Movie Dialogs^42^ restricted to words containing only letters and apostrophes. Each vocabulary consisted of the 1,024 words of the original set followed by the most frequent words in the corpus that have a pronunciation in the LibriSpeech lexicon^43^, until the target size was reached. For each vocabulary, we trained a 5-gram language model^34^ with modified Kneser–Ney smoothing^44^ on all corpus sentences of 4–8 words composed entirely of in-vocabulary words. As with the original 1,024 vocabulary, the expanded lexicons used the first LibriSpeech pronunciation of each added word, with stress removed. The neural decoders, beam width, and all decoding hyperparameters for results in Supplementary Figure 3 were unchanged from Fig. 1; only the n-gram model and lexicon differed. For each expanded lexicon size, we re-ran inference with each decoder and performed beam search guided by the corresponding expanded-lexicon n-gram model. We provided 10 hypotheses per decoder, along with each decoder’s greedy phoneme sequence, to the LLM merger. The LLM merger was identical to the model used in the main results and was not retrained for expanded-vocabulary simulations.

### Performance metrics

#### Error rates

We calculated word error rate (WER), phoneme error rate (PER), and character error rate (CER) using Levenshtein alignment between decoded and ground-truth sequences. For the calculation of WER, we converted transcripts to lowercase, removed punctuation, and normalized whitespaces. As in the original study^7^, to make error rates robust to variations in word, phoneme, and character counts across sentences, we partitioned test trials into consecutive groups of ten (each trial comprised one sentence). For the 249-trial test set, this yielded 24 groups of ten trials (pseudo-blocks) and one final group of nine (25 total). Within each pseudo-block *b*, the error rate was equal to the total number of substitutions (*S*), deletions ( *D*) and insertions (*I*) across each sentence *i* ∈ *b* divided by the total number of ground-truth units (i.e., words, phonemes, or characters, *N*):

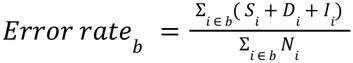

We therefore gave each ground-truth unit equal weight within pseudo-block error rate calculations, rather than averaging sentence-level percentages. The results report pseudo-block error rates except for those in Figure 2c, which shows per-phoneme substitutions and deletion rates of the greedy outputs pooled over the entire test set and the 10 decoders of each family (see statistical analyses section), and Figure 3d–g, which uses sentence-level WER to classify merger outcomes and relate changes in decoding errors to semantic similarity. For the phoneme analyses in Figures 2c, 4d–f, and Supplementary Fig. 2a, we calculate PER from greedily selected neural decoder outputs. We assessed CER on the decoded text following beam search or LLM merging (Supplementary Fig. 2b). Because insertions contribute errors without increasing the number of ground-truth units, WER and PER can exceed 100%.

### Semantic similarity

As the WER alone does not directly measure the extent to which the decoded sentence preserves the meaning of the ground-truth sentence, we also calculated their semantic similarity using the cosine similarity between embeddings from sentence-transformers/all-MiniLM-L6-v2 (https://huggingface.co/sentence-transformers/all-MiniLM-L6-v2)^45,46^. As when calculating WER, we stripped sentences of punctuation and converted them to lowercase prior to calculating semantic similarity. To obtain sentence-level embeddings, we averaged together token-level representations of the model’s last layer, ignoring any padding introduced by the attention mask, and L_2_-normalized the result. We defined semantic similarity as 100 x cosine similarity and the change in semantic similarity associated with the merger as the similarity between ground-truth sentence and the merger-decoded sentence minus the similarity between the ground-truth sentence and the top beam hypothesis of decoder_0_ (Fig. 3d).

### Decoding speed

To measure decoding speed, we performed offline inference with decoder_0_ at intervals of 960 ms and processed the resulting sequence of predictions with a silence detector^7^. The silence detector averages the summed probabilities of silence and CTC blank tokens over the most recent eight output frames of the decoder (prior to any beam search) and triggers when this mean exceeds 0.8875. As each output frame spans 120 ms (the feature sampling rate of 33 Hz downsampled by the stride of the convolutional front-end), eight frames span the 960 ms since the last intermediate prediction. When the detector triggers, the terminal silence interval is subtracted from elapsed time to estimate attempted-speech duration. If it does not trigger, the time of the final output frame defines the endpoint. Similarly to error rates, we report the median words per minute (WPM) over pseudo-blocks (Fig. 1c). For each pseudo-block *b*, we define WPM as 60 times the summed ground-truth word counts within each sentence (*N_i_*) divided by the summed attempted-speech duration (in s) within each sentence (Δ*t_i_*), measured from the go cue:

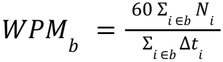

We defined pseudo-block correct words per minute (cWPM, Fig. 1d) as 60 times the number of ground-truth word counts minus the Levenshtein alignment substitutions (S), deletions (D) and insertions (I) summed across all sentences within the pseudo-block, divided by the total attempted-speech duration (in s):

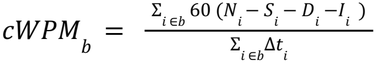

For configurations involving the LLM merger, Δ*t_i_* is obtained from the base decoder (decoder₀), while *S*_i_, *D_i_*, and *I*_i_ are calculated from the merger output. We did not include beam-search or LLM-generation runtime latency in WPM and cWPM calculations.

### Analysis of merger outcomes

We classified LLM merger outcomes post hoc using decoder_0_’s outputs as a baseline. We designated a trial as improved, unchanged or degraded according to whether the merger decreased, preserved or increased its WER relative to decoder_0_.

We assigned pool recoverability (Fig. 3f) in the following order: (i) the baseline was already correct; (ii) otherwise, at least one pool hypothesis exactly matched the ground-truth reference; (iii) otherwise, the pool contained a hypothesis with lower WER than the baseline; or (iv) no pool hypothesis improved on the baseline.

For the trials in which the merger’s output differed from the baseline, we categorized the origin of that output within the hypothesis pool (Fig. 3g) by counting how many of the 10 decoders ranked the merger’s output first (i.e., how many decoders had it as their top beam hypothesis) after applying the same text normalization used for WER calculations. The categories were:

- Strict majority: the merger output was the top hypothesis of at least 6 decoders.
- Plurality: the merger output had the largest top-hypothesis vote count, including cases where it tied for the largest count, with no more than 5 votes.
- Minority: the merger output was ranked first by at least one decoder but had fewer votes than the leading candidate.
- Deeper in the beam: the merger output present in the candidate pool only below rank 1.
- Outside the pool: the merger output was absent from the candidate pool, i.e. newly generated.

### Electrode subsampling and scaling

To assess how decoding performance depends on the number and layout of electrodes (Fig. 4), we retrained the GRU- and conformer-based decoders on subsets of electrodes, retaining both features (eHGA and LFS) for each selected electrode. We applied three subsampling schemes to the array’s channel layout (3-mm-pitch, 23×11 grid arrangement), generating three subsets of decreasing size with each scheme:

1. Evenly spaced thinning (Fig. 4 a,d) selected 127 (alternating electrodes in a checkerboard pattern), 72 (every second row and column) and 32 (every third row and column) electrodes.
2. Centered area windows (Fig. 4 b,e) selected contiguous windows around the array center (arrays of shape 15 × 7, 11 × 5, and 7 × 5; 105, 55 and 35 electrodes, respectively).
3. Poisson-disk subsets (Fig. 4 c,f) selected evenly spread electrodes across the array while avoiding local clusters^47,48^. Because the electrodes lie on a regular lattice, we generated each subset by greedy sample elimination^49^. Starting from the full array, we repeatedly removed the electrode whose nearest remaining neighbor was closest, breaking ties at random with a fixed seed, until the target count remained. This approach selected subsets of 127, 72, and 32 electrodes.

For each electrode subset we trained each decoder with 10 random seeds. We held all architecture and training settings fixed across electrode subsets except for the input dimensionality. For each architecture and subsampling scheme, we fit a power law function to WER/PER as a function of electrode count, N, by least-squares regression of log WER/PER on log N over the values of all decoder seeds:

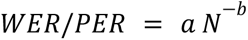

We obtained predictions for performance at 500 and 1,000 electrodes by extrapolating from these fits, and assessed uncertainty by bootstrap resampling over seeds (300 resamples with each electrode count, 95% CIs). For the LLM merger (Fig. 4a-c, square scatters), we fine-tuned a separate merger for each subset’s decoders as described in the LLM fine-tuning section. For the 253-electrode condition, we used the merger from previous results (Fig. 1,3).

### Statistical analyses

All analyses involved one participant; repeated sentences and training seeds characterized within-participant variation. Unless stated otherwise, we compared error rates and decoding rates across the 25 test pseudo-blocks (see error rates section) with paired two-sided Wilcoxon signed-rank tests (WSRT; exact p-values, or a normal approximation when at least one pseudo-block had identical values in the two conditions). Because comparisons involving the same test sentences (Fig. 1b,d, Fig. 3b) are not independent, we adjusted p-values for multiple comparisons with Holm’s sequential Bonferroni procedure^50^. An adjusted p < 0.05 was considered significant. Sample sizes and raw and adjusted p-values are listed in Supplementary Table S6. Unless stated otherwise, we obtained 95% confidence intervals by a percentile bootstrap (2.5th–97.5th percentiles), resampling pseudo-blocks with replacement (2,000 resamples; 1,000 for Supplementary Fig. 3).

### Decoding accuracy and decoding rates

We compared WER, cWPM (Fig. 1b,d), greedy phoneme error rate (PER) and character error rate (CER; Supplementary Fig. 2) between configurations by WSRT, with Holm adjustment across 10 comparisons for WER, cWPM and CER and 7 for PER. PER excludes the merger comparisons because greedy phoneme sequences precede the language model. The single WPM comparison between the optimized GRU and the conformer (Fig. 1c) was not adjusted.

### Robustness across training seeds and test sets

We summarized each decoder by its median WER (or PER) across pseudo-blocks. Because decoders of different configurations were trained independently, in Supplementary Figure 1, we compared each configuration with unpaired two-sided exact permutation tests on the rank sum (equivalent to an exact Mann–Whitney U test; n = 10 decoders per configuration). P-values were separately Holm-adjusted across the 7 comparisons for each panel (test set).

### Phoneme-level analysis

We computed phoneme error rates (PERs) in Figure 2c from the greedy phoneme sequences of the 10 decoders of each architecture on the test set. We removed lexical stress, ignored word-boundary tokens, and further omitted phonemes with fewer than five occurrences in the test set (ZH and OY), retaining 37 of 39 ARPABET phonemes for this particular analysis. For overall comparisons between architectures, we computed the PER of each decoder over all test phonemes and applied a two-sided exact permutation test on the rank sum across the 10 decoders per architecture (equivalent to an exact Mann–Whitney U test). We tested for systematic relationships between training frequency (the number of occurrences of the phoneme in the training labels), the pooled PER of each architecture, and the relative error reduction from GRU to conformer (100 × (GRU − conformer) / GRU), with two-sided Spearman rank correlations (n = 37 phonemes).

### LLM merger analysis

In Fig. 3b, we compared decoder₀, ROVER and the LLM merger pairwise (three total comparisons) using Holm-adjusted WSRT. Each architecture shared the same bootstrap resamples so that confidence intervals of differences between architectures were paired. For the sweep over hypotheses per decoder (Fig. 3c), we compared the LLM merger at each k > 1 with k = 1 (four total comparisons) and the merger at each k with ROVER (five total comparisons). Each set of comparisons was separately Holm-adjusted. In Supplementary Fig. 6, we compared each Qwen3 base model (1.7B, 4B, 8B, 32B) with decoder₀ (four total Holm-adjusted comparisons; panel a), and the fine-tuned merger with the zero-shot model (same base model and prompt) at each k (five total Holm-adjusted comparisons; panel b). We list pairwise comparisons between model sizes in the Supplementary Table S6. We assessed the relationship between per-sentence changes in WER and semantic similarity with a two-sided Spearman rank correlation across the 51 sentences whose output the merger changed (Fig. 3d).

### Scaling with training data and electrode count

We modeled WER/PER as a power law of hours of training data (Fig. 2a) and electrode count (Fig. 4) by least-squares linear regression of log WER/PER on log hours of data/electrode count for all single-decoder seeds (Fig. 2a: 100 models, 10 seeds × 5 data volumes × 2 architectures; Fig. 4a–f: 80 decoders per panel, 10 seeds × 4 electrode counts × 2 architectures). We tested for differences in the power-law exponent of fits between conformer- and GRU-based decoders with two-sided t tests (96 d.f. in Fig. 2a, 76 d.f. in Fig 4). In Figure 4, we Holm-adjusted p-values across the three subsampling schemes within each metric (WER/PER). We extrapolated the training data needed to reach 5% WER from each fit in Fig. 2a. For the Fig. 2a fits, we calculated 95% confidence intervals of the exponents and of the data volume needed to reach 5% WER from 20,000 re-fits, in which we resampled the seeds with replacement within each data volume. The shaded bands in Figs. 2a and 4 show the 5th–95th percentile range of the fitted curves across 300 such re-fits, with seeds resampled within each data volume (Fig. 2a) or electrode count (Fig. 4).

### Simulated larger vocabularies

We compared performance on the largest vocabulary (39,378 words) with the original 1,024-word results by paired two-sided WSRT across the 25 test separately for each decoder and merger, for WER, CER and (decoders only) greedy PER, with Holm adjustment across these metrics within each system. WER was Holm-adjusted within each decoder. Intermediate vocabulary sizes are reported only descriptively (median and 95% bootstrap CI of the median WER, 1,000 resamples).

## Data availability

Source-study recordings are distributed through the controlled-access dataset accompanying the original study^7^. Dataset metadata are public, whereas access to the recording files requires approval under the archive’s access conditions.

## Supplementary figures

**Supplementary Figure 1:**
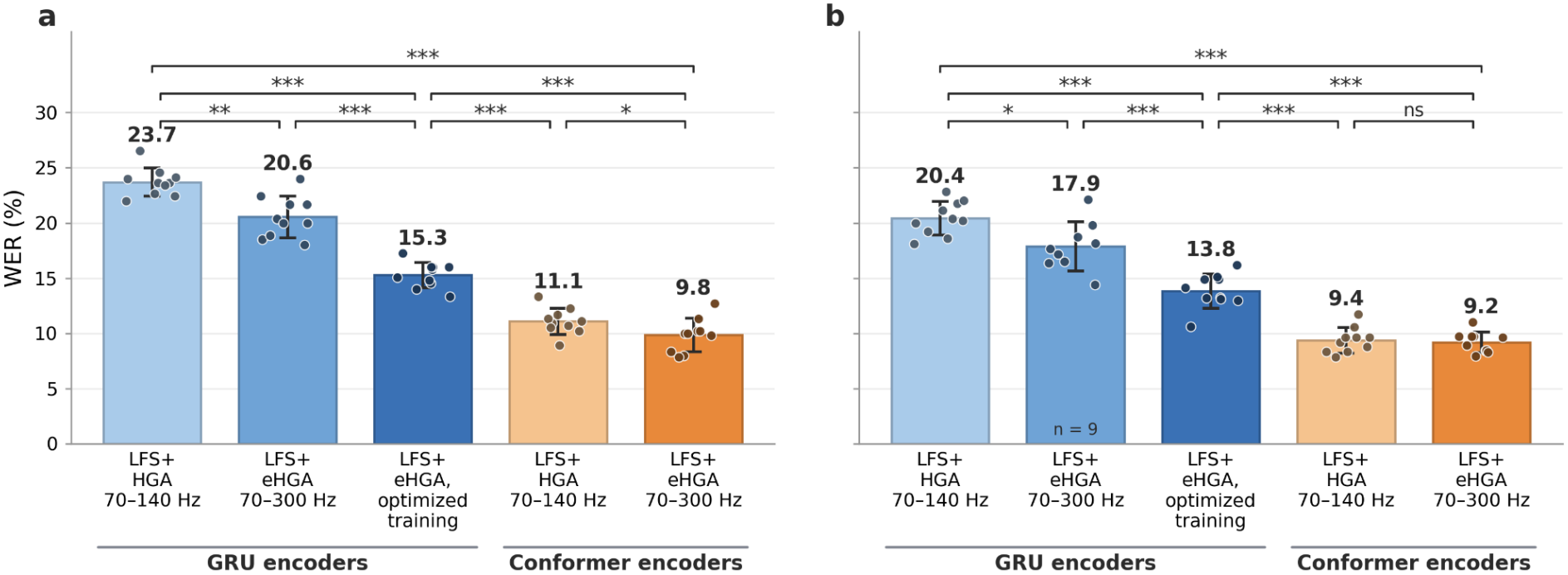
Word error rate across training seeds and test sets. (a) WER on the test set from the original study^7^ for each single-decoder configuration. (b) Same as in a, but instead on a testing sentence set that was not used in the original study. In each plot, circles depict median WER from a single decoder (across pseudo-blocks; 10 decoders initialized with differing random seeds were trained per condition), bar heights depict means (across seeds), error bars depict std. devs. (across seeds), and significance markers were computed using two-sided exact permutation tests with Holm-Bonferroni correction across n=10 seeds (ns, not significant; *: p < 0.05; **: p < 0.01; ***: p < 0.001).

**Supplementary Figure 2:**
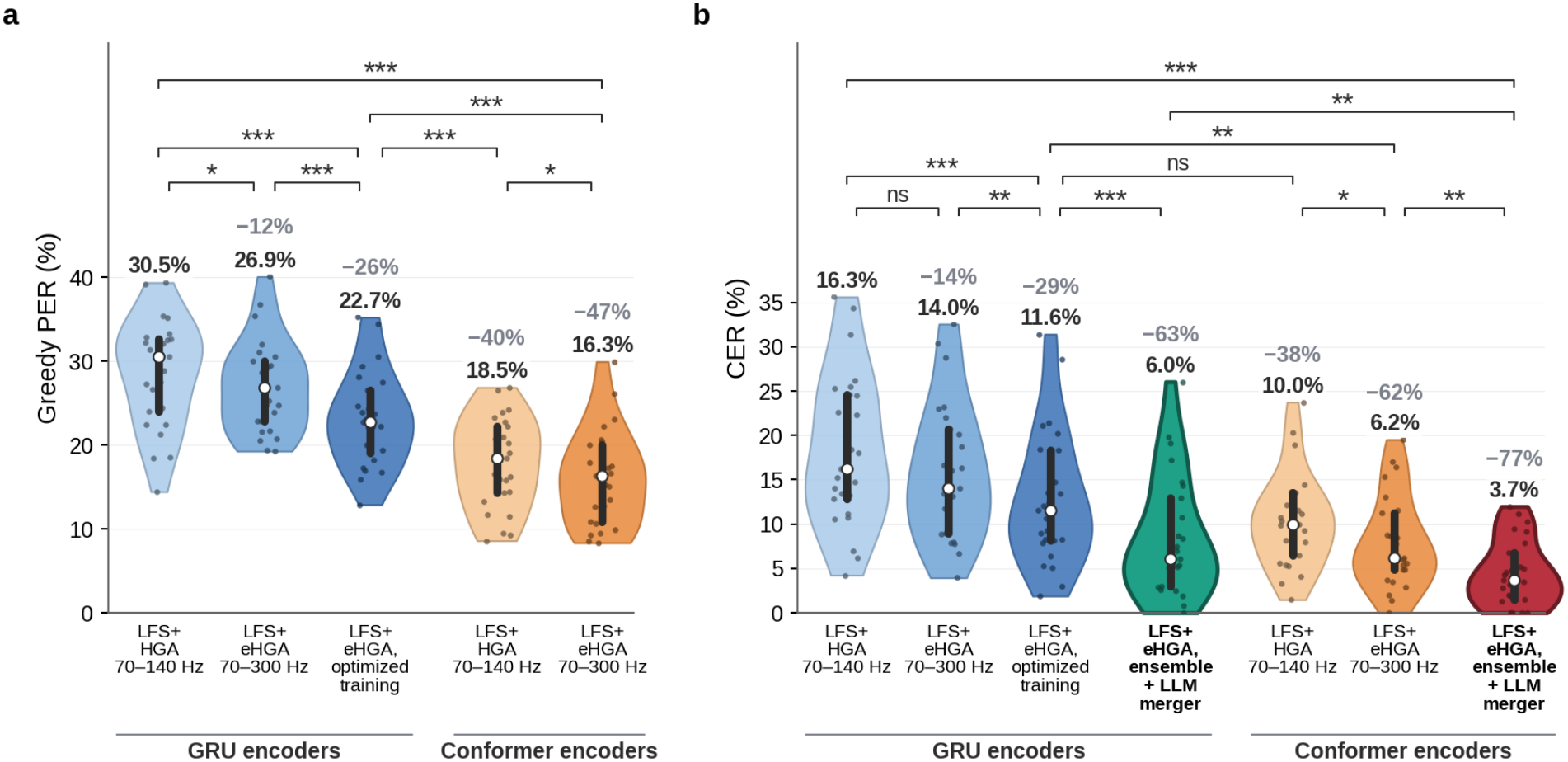
Greedy phoneme error rate and character error rate across decoder configurations. **(a–b)** Greedy phoneme error rate (PER; a) and character error rate (CER; b) distributions with the decoder configurations from Figure 1b. In each plot, hollow circles and black percentages depict medians, bars depict interquartile ranges, gray percentages convey change relative to the baseline decoder, and significance markers were determined using Wilcoxon signed-rank tests with Holm-Bonferroni correction across n = 25 pseudo-blocks (ns, not significant; *: p < 0.05; **: p < 0.01; ***: p < 0.001).

**Supplementary Figure 3:**
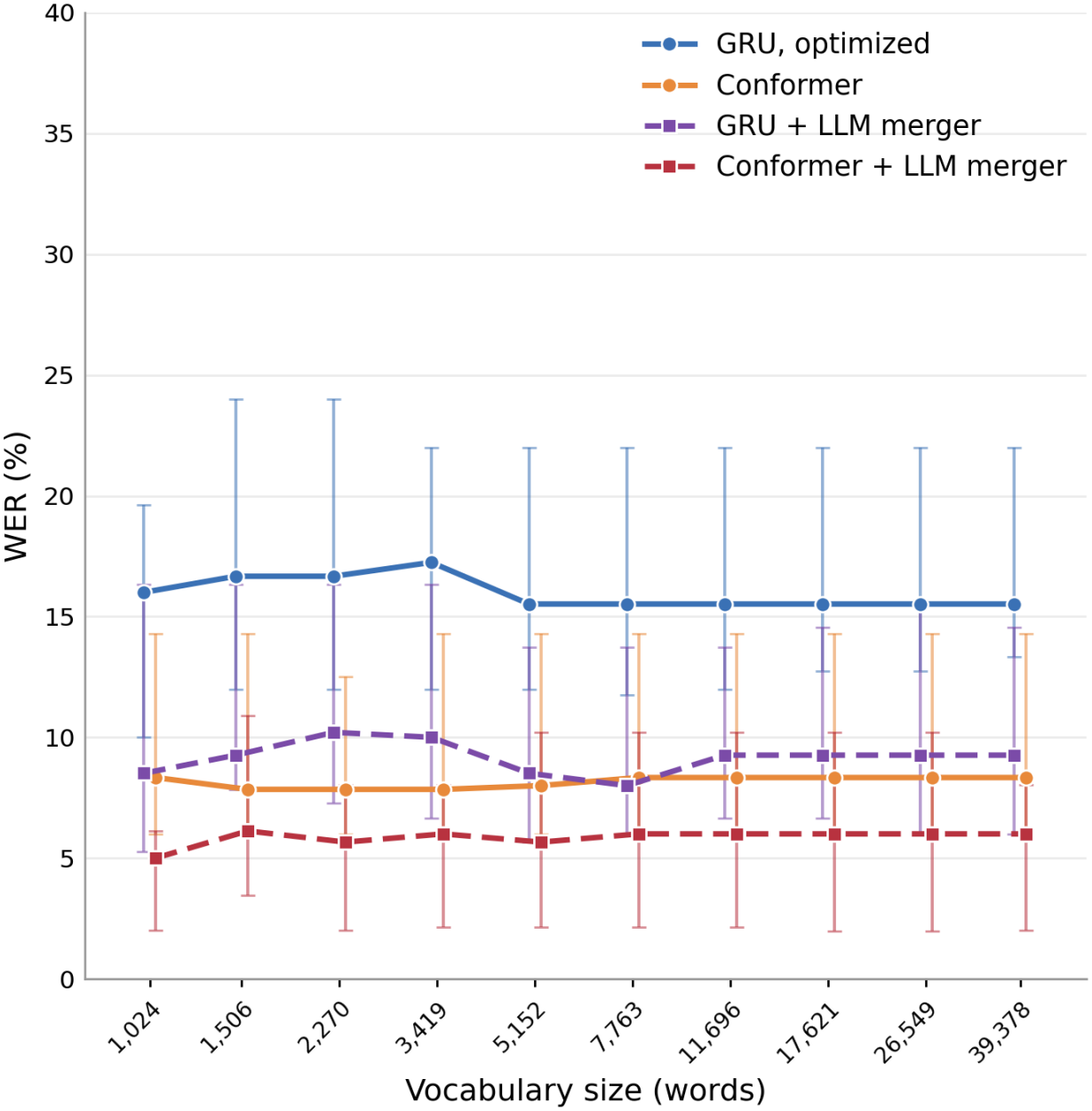
Decoding accuracy remains stable when simulating larger vocabularies. Decoded WER on the test set as a function of the vocabulary size used to constrain beam search and to train the n-gram model, for the optimized GRU and conformer (decoder₀ of each; solid lines) and for the LLM merger applied to each 10-decoder ensemble (dashed lines). Points show the median across 25 test pseudo-blocks and error bars show 95% bootstrap confidence intervals.

**Supplementary Figure 4:**
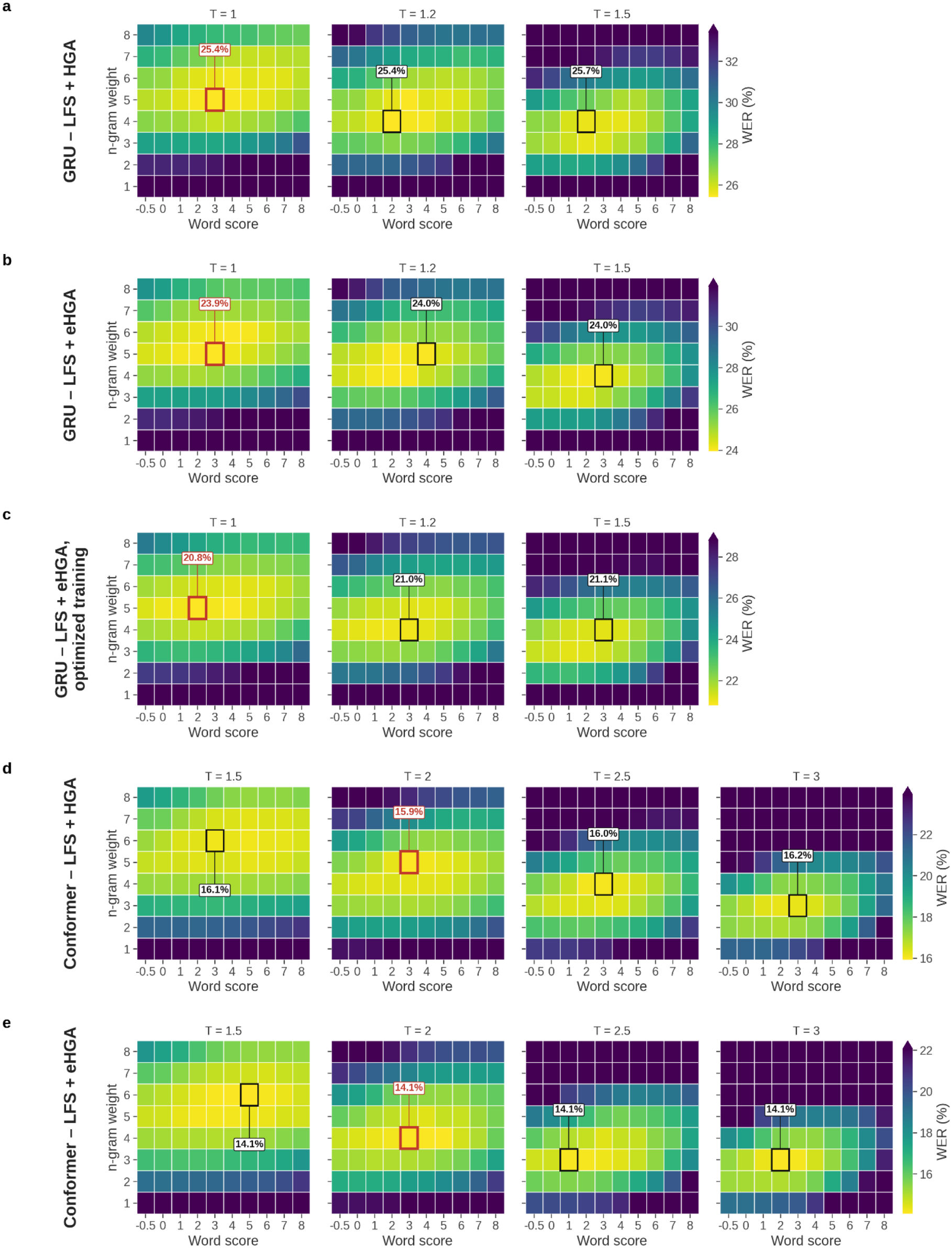
Tuning of beam-search hyperparameters on the validation set. Mean validation WER of the n-gram model across 3 neural-decoder training seeds as a function of n-gram weight, word score and softmax temperature (T) for (a) GRU with LFS + HGA features, (b) GRU with LFS+eHGA features, (c) optimized GRU with LFS+eHGA features, (d) conformer with LFS + HGA features, and (e) conformer with LFS+eHGA features. Color scales are shared within each row. Box outlines mark the best setting of each configuration, with red box outlines marking the best setting of each configuration across temperatures. The best WER of each configuration varied by at most 0.3 percentage points across temperatures, and the optima involved an n-gram weight in the range [4, 6] and a word score in the range [1, 5].

**Supplementary Figure 5:**
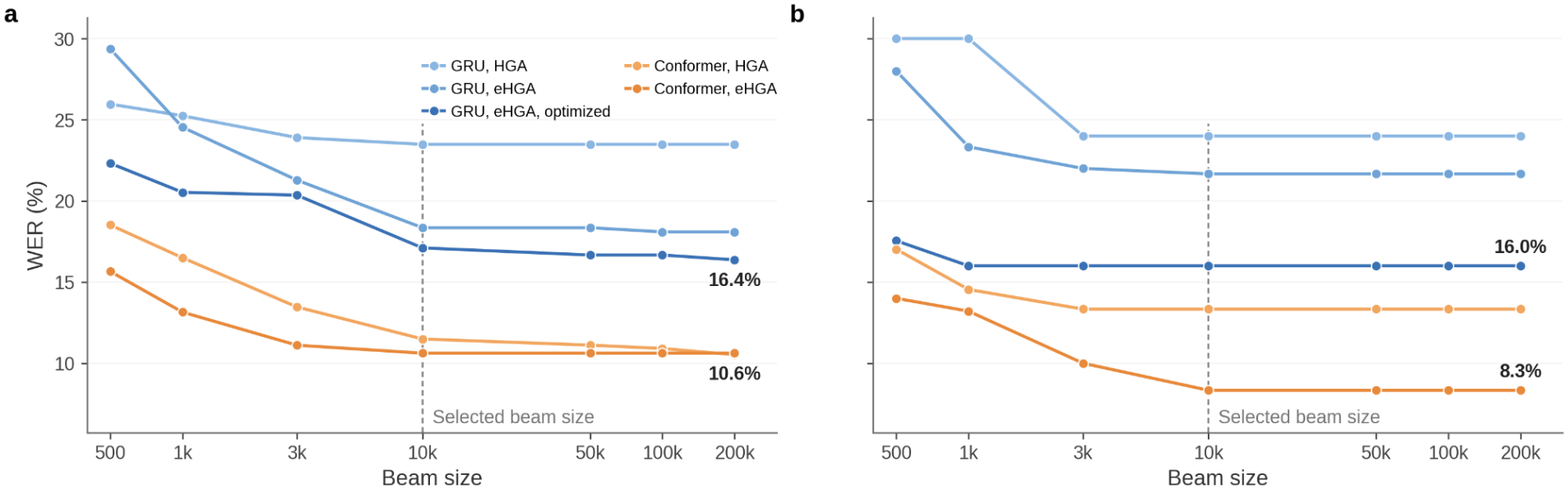
Effect of beam width on word error rate. Median pseudo-block WER of the beam search guided by the n-gram model as a function of beam width on (a) the validation set and (b) the test set. Each line reports performance for each configuration’s decoder_0_ outputs. Beam search parameters (temperature, n-gram weight and word score) match those from Figure 1. The dashed line marks the beam width used for all other results (10,000). WER decreased with beam width, with an elbow at about 10,000. Beyond this, test WER was unchanged and validation WER improved by less than 1.0%.

**Supplementary Figure 6:**
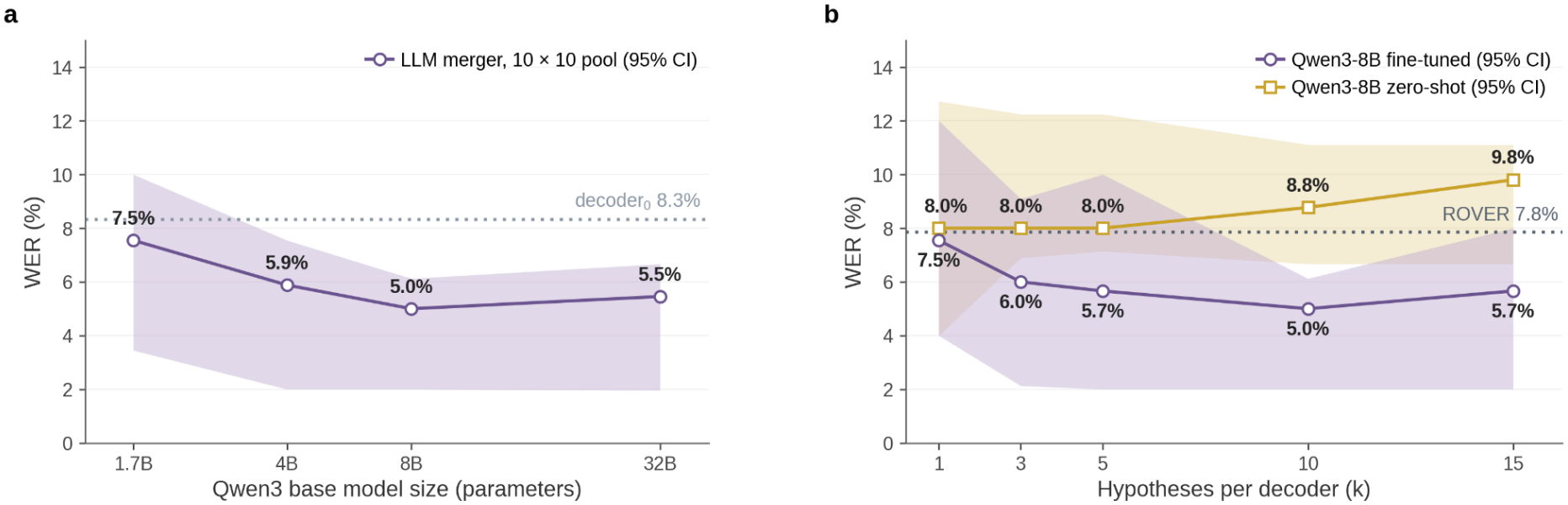
Effect of model size, fine-tuning and pool size on LLM merger accuracy. (a) Median test WER over pseudo-blocks with the full model (including the LLM merger) as a function of the base model size (Qwen3-1.7B, 4B, 8B and 32B; each LoRA fine-tuned on the validation set with the same recipe and seed). The merger receives the top-10 beam hypotheses and the greedy phoneme sequence from each of the 10 conformer eHGA decoders. The dotted line depicts median WER of decoder₀. (b) WER of the Qwen3-8B merger as a function of the number of beam hypotheses per decoder (k) in the prompt, for the LoRA fine-tuned model (purple) and for the same Qwen3-8B model without fine-tuning (zero-shot, yellow), given the identical prompt and candidate pools. The dotted line depicts the median WER of ROVER. In each plot, colored bands depict 95% bootstrap confidence intervals of the median (2,000 resamples across pseudo-blocks).

## Supplementary tables

**Supplementary Table S1.** Model hyperparameterization.

| **Hyperparameter** | **GRU baseline<br>(adapted implementation)** | **GRU optimized** | **Conformer** |
|---|---|---|---|
| Input features | HGA 70–150 Hz + LFS | eHGA 70–300 Hz + LFS | eHGA 70–300 Hz + LFS |
| Input channels | 506 | 506 | 506 |
| Front-end | Conv1d, k = 4, stride 4 | Conv1d, k = 4, stride 4 | 2 × Conv1d, k = 5, strides 4, 1 |
| Encoder layers | 3 bidirectional GRU | 4 bidirectional GRU | 6 Conformer blocks |
| Hidden / model dimension | 500 | 512 | 512 |
| Attention heads | – | – | 8 (64 dim each) |
| Feed-forward dimension | – | – | 1024 (two half-step modules per block) |
| Conformer conv kernel | – | – | 7 (depthwise, GroupNorm with 1 group) |
| Relative position range | – | – | 200 frames |
| Dropout | 0.4 (front-end and between GRU layers) | 0.4 (same) | front-end 0.2; feed-forward 0.4; attention weights 0.1; attention output 0.2; conv module 0.2 |
| Stochastic depth | – | – | 0 → 0.4 (linear over blocks) |
| Intermediate CTC | – | – | after block 2 (loss weight 0.3) |
| Word-count head | linear, last frame, weight 0.1 | same | linear, mean over frames, weight 0.1 |
| In-model augmentation | – | – | time warp, time mask, electrode mask (see below) |
| CTC output classes | 41 | 41 | 41 |
| Trainable parameters | 13.1 M | 18.4 M | 27.5 M |

**Supplementary Table S2.** Training hyperparameterization.

| **Hyperparameter** | **GRU baseline** | **GRU optimized** | **Conformer** |
|---|---|---|---|
| Loss | CTC + 0.1 × word-count CE | same | CTC + 0.3 × intermediate CTC + 0.1 × word-count CE |
| Optimizer | AdamW (β = 0.9, 0.999) | AdamW (β = 0.9, 0.999) | AdamW (β = 0.9, 0.999) |
| Weight decay | 1e-5 | 1e-5 | 1e-3 |
| Learning-rate schedule | constant 1e-3 | One-cycle (cosine) | One-cycle (cosine) |
| One-cycle start / peak/ end rate | – | 4e-5 / 1e-3 / 4e-7 | 5e-5 / 5e-4/ 5e-7 |
| One-cycle warm-up fraction | – | 10% of steps | 10% of steps |
| Epochs | 100 | 100 | 150 |
| Batch size (per worker) | 64 | 96 | 32 |
| Data-parallel GPU workers | 4 | 4 | 1 |
| Effective batch size | 256 | 384 | 32 |
| Gradient-norm clipping | 1e-4 | 1e-4 | 1.0 |
| Weight averaging | – | – | EMA of weights, decay 0.999 |
| Early stopping | off (final epoch) | off (final epoch) | off (final epoch) |
| Precision | fp32 | fp32 | fp32 |

CE denotes cross-entropy; EMA denotes exponential moving average.

**Supplementary Table S3.** Training-data augmentation hyperparameterization.

| **Augmentation** | **GRU baseline** | **GRU optimized** | **Conformer** | **Description** |
|---|---|---|---|---|
| Time jitter | yes | yes | yes | random crop of 90% of the window; start drawn from the first 5% to 10% of samples |
| Additive noise | σ = 0.0027 | σ = 0.0027 | σ = 0.0027 | white Gaussian noise on every sample |
| Channel offset | σ = 0.028 | σ = 0.028 | – | one Gaussian offset per channel, constant over time |
| Blackout | p = 0.05, up to 5% of window | p = 0.05, up to 5% of window | p = 0.05, up to 5% of window | zero a random contiguous span |
| Gain scaling | 0.955–1.071 | 0.955–1.071 | 0.955–1.071 | one uniform multiplicative factor per trial |
| Time warp | – | – | p = 1; 1–5 control points; factor std. dev. 0.1, clipped to 0.5–2.0 | smooth non-linear stretch of the time axis |
| Time mask | – | – | 5–15% of time steps; spans of 5–13 samples (0.15–0.39 s) | contiguous spans replaced by a learned mask vector; fraction and span length drawn per batch, positions per trial |
| Electrode mask | – | – | 0–10% of electrodes | zero whole electrodes (both features) for the full trial; fraction drawn per batch, electrodes per trial |

**Supplementary Table S4.** Beam-search hyperparameterization.

| **Model** | **Condition** | **T** | **α (n-gram weight)** | **β (word score)** | **Beam width** | **Selection** |
|---|---|---|---|---|---|---|
| GRU | HGA | 1 | 4.5 | −0.26 | 10,000 | Fixed baseline settings |
| GRU | eHGA | 1 | 5 | 3 | 10,000 | validation sweep |
| GRU | eHGA, optimized | 1 | 5 | 2 | 10,000 | validation sweep |
| GRU | eHGA optimized + LLM merger | 1 | 5 | 2 | 10,000 | validation sweep |
| Conformer | HGA | 2 | 5 | 3 | 10,000 | validation sweep |
| Conformer | eHGA | 2 | 4 | 3 | 10,000 | validation sweep |
| Conformer | eHGA + LLM merger | 2 | 4 | 3 | 10,000 | validation sweep |

T denotes logit temperature, α the language-model weight and β the word-insertion score

**Supplementary Table S5.** LLM merger hyperparameterization.

| **Group** | **Parameter** | **Value** |
|---|---|---|
| Model | Base model | Qwen3-8B (Qwen/Qwen3-8B); base weights frozen, loaded in 4-bit NF4 quantization (QLoRA) |
| LoRA | Rank r | 16 |
| LoRA | Scaling factor α | 16 |
| LoRA | Dropout | 0.05 |
| LoRA | Target modules | all attention and MLP projections (q_proj, k_proj, v_proj, o_proj, gate_proj, up_proj, down_proj); no bias terms |
| LoRA | Trainable parameters | 43.6 M (0.53% of the 8.2 B base parameters) |
| Data | Training set | decoder outputs of the 10 Conformer eHGA decoders on the 476 validation utterances |
| Data | Input per example | greedy phoneme sequence + top-10 beam hypotheses of each of the 10 decoders (see LLM prompt) |
| Data | Target | ground-truth sentence (lowercase, no punctuation) + end-of-sequence token |
| Data | Augmentation | each utterance repeated 6 times, each copy with an independently shuffled decoder order |
| Data | Training examples | 2,856 (476 × 6) |
| Data | Maximum sequence length | 4,096 tokens |
| Loss | Objective | token-level cross-entropy (teacher forcing) on the target tokens only; prompt tokens masked |
| Optimization | Optimizer | paged AdamW (8-bit) (β1 = 0.9, β2 = 0.999, ε = 1e-8) |
| Optimization | Learning rate | 1 × 10<sup>-4</sup> (linear decay to 0) |
| Optimization | Warm-up | 5 steps |
| Optimization | Weight decay | 0.01 |
| Optimization | Gradient clipping (max norm) | 1.0 |
| Optimization | Batch size | 3 × 2 gradient accumulation = 6 (1 GPU) |
| Optimization | Training length | 1 pass over the 2,856 examples = 476 optimizer steps (equivalent to 6 epochs over the 476 utterances, each with a new decoder order) |
| Optimization | Precision | bfloat16 |
| Optimization | Random seed | 101 |
| Checkpoints | Checkpoint interval | every 80 steps (6 checkpoints: 80, 160, 240, 320, 400, 476) |
| Checkpoints | Final adapter | element-wise mean of the LoRA A and B matrices of all saved checkpoints (no checkpoint selection) |
| Inference | Decoding | greedy (no sampling), at most 48 new tokens, batch size 8; same 4-bit base model as in training |
| Inference | Pool | 10 decoders × top-10 hypotheses + greedy phonemes per decoder (test set) |

**Supplementary Table S6.**
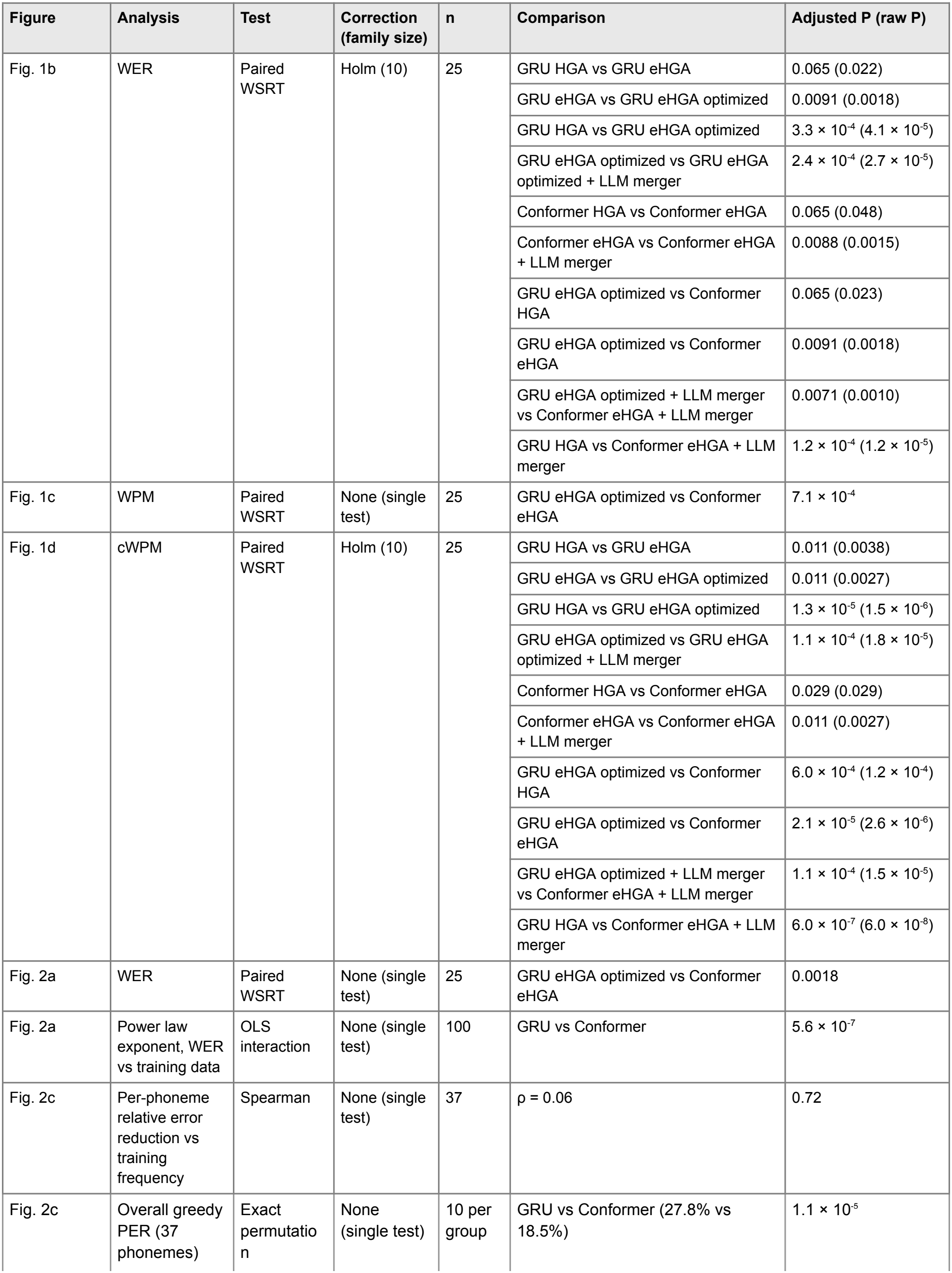
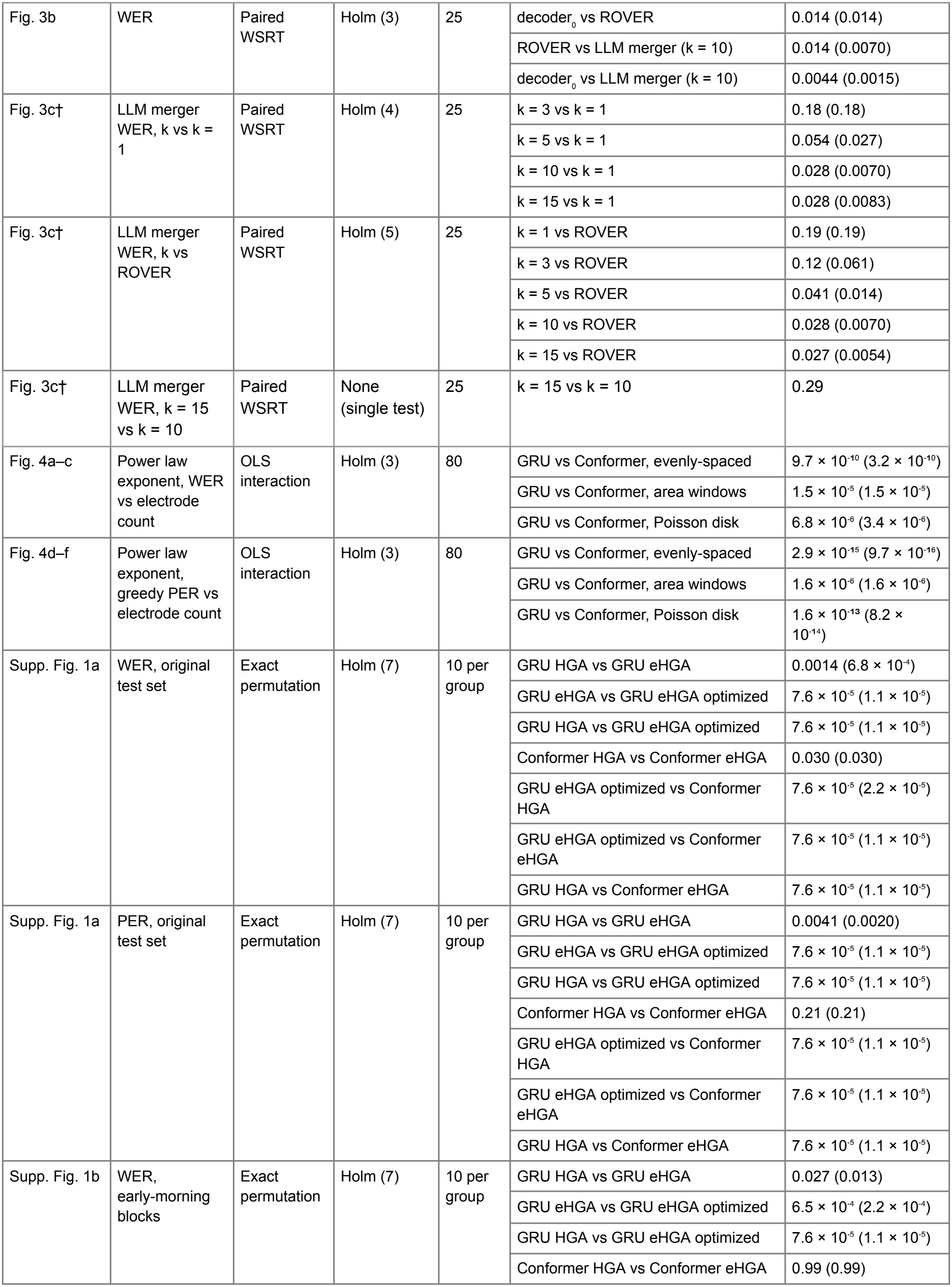
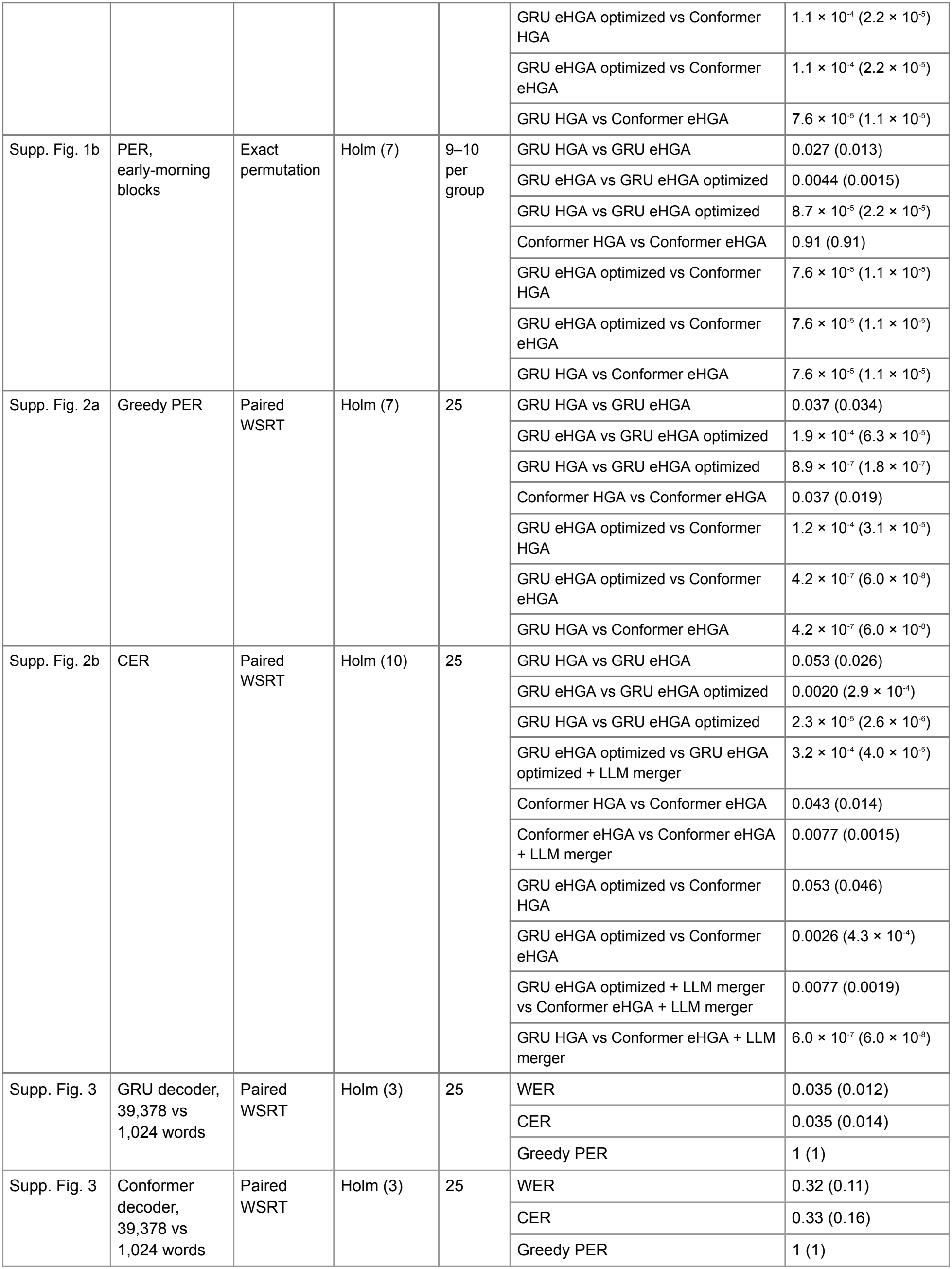
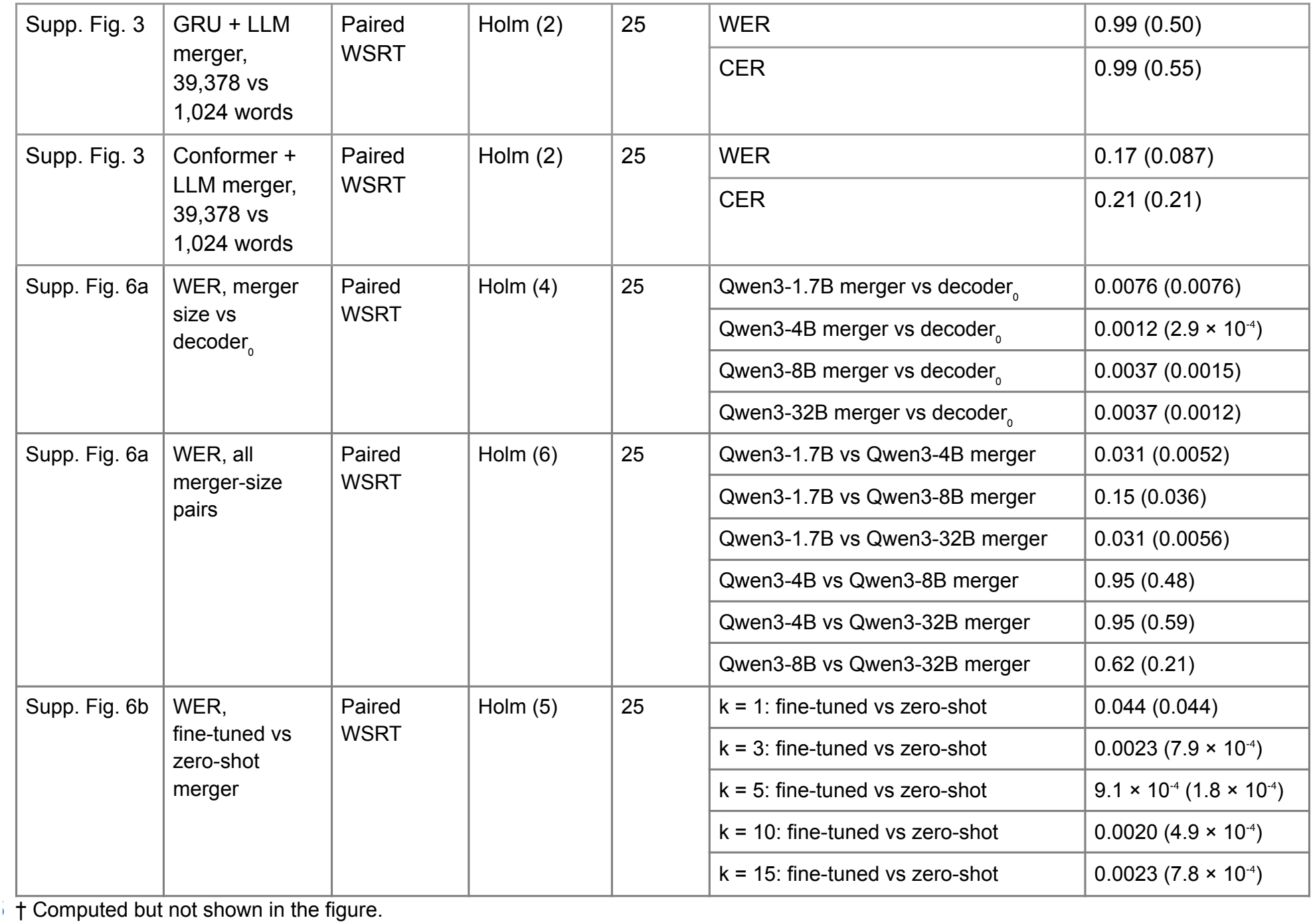
Summary of statistical tests.

## References

1. Linse, K., Aust, E., Joos, M., Hermann, A. & Oliver, D. J. Communication Matters — Pitfalls and Promise of Hightech Communication Devices in Palliative Care of Severely Physically Disabled Patients With Amyotrophic Lateral Sclerosis. 9, 1–18 (2018).

2. Peters, B., O’Brien, K. & Fried-Oken, M. A recent survey of augmentative and alternative communication use and service delivery experiences of people with amyotrophic lateral sclerosis in the United States. Disabil. Rehabil. Assist. Technol. 19, 1121–1134 (2024).

3. Cai, S. et al. Using large language models to accelerate communication for eye gaze typing users with ALS. Nat. Commun. 15, 9449 (2024).

4. Silva, A. B., Littlejohn, K. T., Liu, J. R., Moses, D. A. & Chang, E. F. The speech neuroprosthesis. Nat. Rev. Neurosci. 25, 473–492 (2024).

5. Moses, D. A. et al. Neuroprosthesis for Decoding Speech in a Paralyzed Person with Anarthria. N. Engl. J. Med. 385, 217–227 (2021).

6. Shaeri, M., Yari, A. H., Liu, J. & Shoaran, M. Neural Prostheses for Communication Restoration: Algorithmic, Systemic, and Clinical Perspectives. Preprint at 10.36227/techrxiv.176972150.04568340/v1 (2026).

7. Metzger, S. L. et al. A high-performance neuroprosthesis for speech decoding and avatar control. Nature https://doi.org/10.1038/s41586-023-06443-4 (2023) doi:10.1038/s41586-023-06443-4.

8. Willett, F. R. et al. A high-performance speech neuroprosthesis. Nature 620, 1031–1036 (2023).

9. Jude, J. J. et al. Decoding intended speech with an intracortical brain-computer interface in a person with longstanding anarthria and locked-in syndrome. Preprint at 10.1101/2025.08.12.668516 (2025).

10. Nason-Tomaszewski, S. R. et al. Restoring brain-to-text communication in a person with dysarthria from pontine stroke using an intracortical brain-computer interface. Preprint at 10.64898/2026.02.19.26346583 (2026).

11. Kunz, E. M. et al. Inner speech in motor cortex and implications for speech neuroprostheses. Cell 188, 4658–4673.e17 (2025).

12. Card, N. S. et al. An Accurate and Rapidly Calibrating Speech Neuroprosthesis. N. Engl. J. Med. 391, 609–618 (2024).

13. Card, N. S. et al. Long-term independent use of an intracortical brain-computer interface for speech and cursor control. 2025.06.26.661591 Preprint at 10.1101/2025.06.26.661591 (2025).

14. Brannigan, J. F. M. et al. Brain–computer interfaces patient preferences: a systematic review. J. Neural Eng. 21, 061005 (2024).

15. Luo, S. et al. Self-paced silent speech brain-computer interface for device control. Preprint at 10.1101/2025.04.09.25325542 (2025).

16. Brosler, S. C. et al. Simultaneous speech and gesture decoding for multimodal communication in paralysis. Nat. Neurosci. https://doi.org/10.1038/s41593-026-02446-2 (2026) doi:10.1038/s41593-026-02446-2.

17. Gulati, A., et al. Conformer: Convolution-augmented Transformer for Speech Recognition. Preprint at 10.48550/ARXIV.2005.08100 (2020).

18. Li, J., Le, T., Fan, C., Chen, M. & Shlizerman, E. Brain-to-text decoding with context-aware neural representations and large language models. J. Neural Eng. 22, 056026 (2025).

19. Fiscus, J. G. A post-processing system to yield reduced word error rates: Recognizer Output Voting Error Reduction (ROVER). in 1997 IEEE Workshop on Automatic Speech Recognition and Understanding Proceedings 347–354 (IEEE, Santa Barbara, CA, USA, 1997). doi:10.1109/ASRU.1997.659110.

20. Spalding, Z. et al. Shared latent representations of speech production for cross-patient speech decoding. Preprint at 10.1101/2025.08.21.671516 (2025).

21. Natraj, N. et al. Sampling representational plasticity of simple imagined movements across days enables long-term neuroprosthetic control. Cell 188, 1208–1225.e32 (2025).

22. Ticha, M. B. B., et al. Neural Decoding of Overt Speech from ECoG Using Vision Transformers and Contrastive Representation Learning. Preprint at 10.48550/arXiv.2512.04618 (2025).

23. Gruenwald, J. et al. Characterization of High-Gamma Activity in Electrocorticographic Signals. Front. Neurosci. 17, 1206120 (2023).

24. Miller, K. J., Sorensen, L. B., Ojemann, J. G. & Den Nijs, M. Power-Law Scaling in the Brain Surface Electric Potential. PLoS Comput. Biol. 5, e1000609 (2009).

25. Gales, M. & Young, S. The Application of Hidden Markov Models in Speech Recognition. Found. Trends® Signal Process. 1, 195–304 (2008).

26. Kaifosh, P. et al. A generic non-invasive neuromotor interface for human-computer interaction. Nature 645, 702–711 (2025).

27. Sankaran, N., Moses, D., Chiong, W. & Chang, E. F. Recommendations for promoting user agency in the design of speech neuroprostheses. Front. Hum. Neurosci. 17, 1298129 (2023).

28. Henighan, T., et al. Scaling Laws for Autoregressive Generative Modeling. Preprint at 10.48550/arXiv.2010.14701 (2020).

29. Fogg, Z. M. et al. A generalizable speech neuroprosthesis. Preprint at 10.64898/2026.07.23.739430 (2026).

30. Ye, J. et al. A Generalist Intracortical Motor Decoder. in Advances in Neural Information Processing Systems 38 122532–122572 (Neural Information Processing Systems Foundation, Inc. (NeurIPS), San Diego, California, USA and Mexico City, Mexico, 2025). doi:10.52202/085713-3692.

31. Graves, A., Fernández, S., Gomez, F. & Schmidhuber, J. Connectionist temporal classification: labelling unsegmented sequence data with recurrent neural networks. in Proceedings of the 23rd international conference on Machine learning - ICML ’06 369–376 (ACM Press, Pittsburgh, Pennsylvania, 2006). doi:10.1145/1143844.1143891.

32. Yang, Y.-Y., et al. TorchAudio: Building Blocks for Audio and Speech Processing. Preprint at 10.48550/arXiv.2110.15018 (2022).

33. Kahn, J., et al. Flashlight: Enabling Innovation in Tools for Machine Learning. Preprint at 10.48550/arXiv.2201.12465 (2022).

34. Heafield, K. KenLM: Faster and smaller language model queries. in Proceedings of the sixth workshop on statistical machine translation 187–197 (2011).

35. Fort, S., Hu, H. & Lakshminarayanan, B. Deep Ensembles: A Loss Landscape Perspective. Preprint at 10.48550/arXiv.1912.02757 (2020).

36. Benster, T., Wilson, G., Elisha, R., Willett, F. R. & Druckmann, S. A Cross-Modal Approach to Silent Speech with LLM-Enhanced Recognition. Preprint at 10.48550/arXiv.2403.05583 (2024).

37. Willett, F. R., et al. Brain-to-Text Benchmark ’24: Lessons Learned. Preprint at 10.48550/arXiv.2412.17227 (2024).

38. Yoon, S. et al. Neural decoding of speech using deep neural ensembles. Preprint at 10.64898/2026.06.02.729705 (2026).

39. Yang, A., et al. Qwen3 Technical Report. Preprint at 10.48550/arXiv.2505.09388 (2025).

40. Hu, E. J., et al. LoRA: Low-Rank Adaptation of Large Language Models. Preprint at 10.48550/arXiv.2106.09685 (2021).

41. Bird, S., Klein, E. & Loper, E. Natural Language Processing with Python. (O’Reilly, Cambridge, 2009).

42. Danescu-Niculescu-Mizil, C. & Lee, L. Chameleons in imagined conversations: A new approach to understanding coordination of linguistic style in dialogs. in Proceedings of the 2nd workshop on cognitive modeling and computational linguistics 76–87 (2011).

43. Panayotov, V., Chen, G., Povey, D. & Khudanpur, S. Librispeech: An ASR corpus based on public domain audio books. in 2015 IEEE International Conference on Acoustics, Speech and Signal Processing (ICASSP) 5206–5210 (IEEE, South Brisbane, Queensland, Australia, 2015). doi:10.1109/ICASSP.2015.7178964.

44. Chen, S. F. & Goodman, J. An empirical study of smoothing techniques for language modeling. Comput. Speech Lang. 13, 359–393 (1999).

45. Reimers, N. & Gurevych, I. Sentence-BERT: Sentence Embeddings using Siamese BERT-Networks. in Proceedings of the 2019 Conference on Empirical Methods in Natural Language Processing and the 9th International Joint Conference on Natural Language Processing (EMNLP-IJCNLP) 3980–3990 (Association for Computational Linguistics, Hong Kong, China, 2019). doi:10.18653/v1/D19-1410.

46. Wang, W., et al. MiniLM: Deep Self-Attention Distillation for Task-Agnostic Compression of Pre-Trained Transformers. Preprint at 10.48550/arXiv.2002.10957 (2020).

47. Duraivel, S. et al. High-resolution neural recordings improve the accuracy of speech decoding. Nat. Commun. 14, 6938 (2023).

48. Chiang, C.-H. et al. Flexible, high-resolution thin-film electrodes for human and animal neural research. J. Neural Eng. 18, 045009 (2021).

49. Yuksel, C. Sample Elimination for Generating Poisson Disk Sample Sets. Comput. Graph. Forum 34, 25–32 (2015).

50. Holm, S. A Simple Sequentially Rejective Multiple Test Procedure. Scand J Stat. 6, 65–70 (1979).

